# Open relationships: Thousands of pores per gill cell connect symbiont chambers to seawater in deep-sea mussels

**DOI:** 10.64898/2026.12.01.770507

**Authors:** Rebekka S. Janke, Maximilian Franke, Julian Hennies, Nicole L. Schieber, Jerónimo Cifuentes-Anticevic, Yannick Schwab, Nicole Dubilier, Nikolaus Leisch

**Author notes:** Corresponding authors: Nikolaus Leisch, Nicole Dubilier. Shared co-authorship (Rebekka S. Janke, Maximilian Franke).

## Abstract

Where microbial symbionts live on or within their hosts plays a central role in shaping how the partners interact with each other and with their environment. In deep-sea mussels, sulfur- and methane-oxidizing bacteria use compounds from vent and seep fluids to produce organic nutrients for their hosts. The position of these bacteria in the gill influences their access to substrates and the removal of metabolic by-products, yet their spatial organization has rarely been compared across mussel species. Here, we used focused ion beam-scanning electron microscopy (FIB-SEM) and transmission electron microscopy (TEM) to examine symbiont localization in eight deep-sea mussel species. We identified three distinct arrangements: ectosymbionts attached to the apical cell surface, extracellular endosymbionts housed in seawater-connected chambers embedded within host cells, and intracellular endosymbionts enclosed in vacuoles. In *Bathymodiolus puteoserpentis*, the apical surface of symbiont-bearing gill cells was densely lined with pores averaging approximately 120 nm in diameter, with an estimated 4,800 pores per cell.

These openings are much smaller than the bacteria and lead into a network of channels connecting seawater to a continuous chamber shared by sulfur- and methane-oxidizing symbionts. We found similar pore-connected chambers in five additional species, all hosting sulfur-oxidizing symbionts. This architecture may enable the exchange of dissolved compounds with seawater while retaining bacteria within host-defined compartments, which may help remove acidic by-products of sulfur oxidation. Our findings reveal that seawater-connected symbiont chambers are widespread among deep-sea mussels and highlight a previously underrecognized strategy for maintaining beneficial bacteria within animal hosts.

## Introduction

In many intimate animal-microbe symbioses, hosts maintain beneficial microbes in spatially defined niches that couple symbiont retention with regulated metabolic exchange (Bright & Bulgheresi, 2010; Chomicki et al., 2020; McFall-Ngai et al., 2013). Symbiont localization is a key determinant of the host-microbe interface: microbial partners may reside on host surfaces, occupy extracellular crypts or tissue spaces, or live intracellularly, often within host-derived compartments (Bright & Bulgheresi, 2010; Douglas, 2020; Fronk & Sachs, 2022; McCutcheon, 2021). Spatial confinement can stabilize symbiont localization and reduce loss, while compartmentalization and host-controlled provisioning can help regulate symbiont proliferation and channel symbiont-derived metabolites toward host tissues (Chomicki et al., 2020; Douglas, 2020). However, the same host boundaries that retain symbionts also impose transport constraints: nutrients, cofactors, waste products, metabolites, and signalling molecules must cross epithelia, cells, or membranes rather than diffuse freely (Fronk & Sachs, 2022; McCutcheon, 2021). Host architecture therefore faces a recurrent challenge in intimate symbioses: retaining microbial partners within defined host-associated niches while maintaining regulated molecular exchange across the host-microbe interface.

This challenge is particularly pronounced in chemosynthetic symbioses, where microbial symbionts must simultaneously interact with two distinct environments: the host, from which they receive shelter and physiological support, and the surrounding habitat, which supplies the reduced compounds that fuel their metabolism (Dubilier et al., 2008; Sogin et al., 2020). The spatial organization of symbiont-bearing tissues therefore plays a central role in mediating substrate acquisition and metabolite exchange between the external environment, symbionts, and host tissues. In chemosynthetic animals, such structures include symbiont-bearing gills or trophosomes that position microbial partners within host-controlled environments while maintaining access to environmental substrates (Dubilier et al., 2008; Sogin et al., 2020). Although symbiont-bearing cells and tissues have been described in several chemosynthetic systems, including tubeworm trophosomes, lucinid gill bacteriocytes, and bathymodioline mussel gill bacteriocytes (Cavanaugh et al., 2006; Dubilier et al., 2008; Duperron et al., 2013; Roeselers & Newton, 2012; Sogin et al., 2020), most studies have focused on specific cellular, physiological, or molecular features of these associations (Hinzke et al., 2019; Ikuta et al., 2021; Piquet et al., 2022). How these features are integrated at the tissue scale to coordinate substrate delivery, symbiont positioning, and host-symbiont metabolite exchange remains less well resolved.

Bathymodioline mussels provide a powerful system for addressing this relationship because they host sulfur-oxidizing, methane-oxidizing, or mixed chemosynthetic symbiont communities in gill epithelial tissues and depend heavily on these bacteria for nutrition (Distel et al., 1995; Dubilier et al., 2008; Duperron et al., 2006). These contrasting symbiont metabolisms may impose different requirements for substrate delivery, metabolite transfer, and symbiont retention, raising the question of whether host cellular architectures vary with the chemical demands of their symbionts. Their symbionts are acquired horizontally from the environment, requiring host tissues to accommodate environmental bacteria during early development and throughout gill growth while maintaining stable symbiont populations within the gill (Franke et al., 2021; Laming et al., 2018; Wentrup et al., 2014; Won et al., 2003). Vent and seep bathymodioline symbioses have traditionally been interpreted as intracellular, with symbionts enclosed within membrane-bound vacuoles or compartments in gill bacteriocytes (Distel et al., 1995; Dubilier et al., 2008; Duperron et al., 2008). However, the topology of this interface is difficult to resolve from conventional two-dimensional transmission electron microscopy, because continuous extracellular compartments may appear as isolated intracellular vacuoles in single thin sections. Consistent with this problem, three-dimensional ultrastructural analyses of *Bathymodiolus septemdierum* showed that sulfur-oxidizing symbionts occupy interconnected membrane-bound chambers with pathways to the external environment (Ikuta et al., 2021). Exterior openings of symbiont-containing compartments have also been described in other bathymodioline mussels (Zhong et al., 2025), but the distribution of these architectures across species, and their organization in bacteriocytes containing both sulfur- and methane-oxidizing symbionts, remain incompletely characterized. Whether extracellular endosymbiosis is an isolated feature of particular species or a broader cellular organization of bathymodioline symbioses therefore remains unresolved.

Here, we combine focused ion beam-scanning electron microscopy, ruthenium red staining, and comparative transmission electron microscopy to resolve the cellular topology of chemosynthetic symbioses across bathymodioline mussels. We show that sulfur- and methane-oxidizing symbionts in *B. puteoserpentis* occupy a continuous extracellular compartment invaginated within bacteriocytes and connected to the external environment through pores and channels. Comparative analyses reveal that extracellular endosymbiosis is widespread among all examined *Bathymodiolus* mussels, while species of other deep-sea mussel genera can retain their symbionts also ectosymbiotically or in intracellular vacuoles. These findings refine the cellular model of bathymodioline endosymbiosis and show that host cells can generate semi-open symbiotic niches that confine bacteria within host tissues while maintaining access to the external environment.

## Results

### FIB-SEM reveals an open extracellular symbiont compartment

Previous studies on *B. puteoserpentis* showed that sulfur-oxidizing and methane-oxidizing symbionts colonize host tissues during development, but did not resolve how these bacteria are organized within individual bacteriocytes in adult mussels (Franke et al., 2021; Wentrup et al., 2014). We therefore optimized the preservation of the tissue in the field (Montanaro et al., 2016) and processed the fixed samples with a high-pressure freezer and subjected them to freeze substitution to optimize cellular preservation and limit potential extraction or sub-cellular remodeling during the electron microscopy embedding steps. These optimized samples were then used for analysis with focused ion beam scanning electron microscopy (FIB-SEM) to image entire adult bacteriocytes in three dimensions and resolve the ultrastructure of host-symbiont interfaces at nanometer resolution (n= 4).

We then segmented a single bacteriocyte, imaged at 8 nm voxel size, and the apical interface of a bacteriocyte, imaged at 5 nm voxel size. In all imaged bacteriocytes, the bacterial symbionts were located outside the host cytosol within a membrane-bound space formed by invaginations of the apical plasma membrane (**Figure 1 a, b**). Importantly, these invaginations do not form multiple isolated vacuoles. Instead, our reconstruction shows that all symbionts within a bacteriocyte occupy a single continuous extracellular compartment, such that individual bacteria are exposed to the same extracellular medium and both symbiont types can co-occur within the same lumen (**Figure 1 a, b)**. This compartment was structured by narrow membrane channels that connected symbiont-containing regions to one another and to the apical cell surface (**Figure 1 b**).

**Figure 1:**
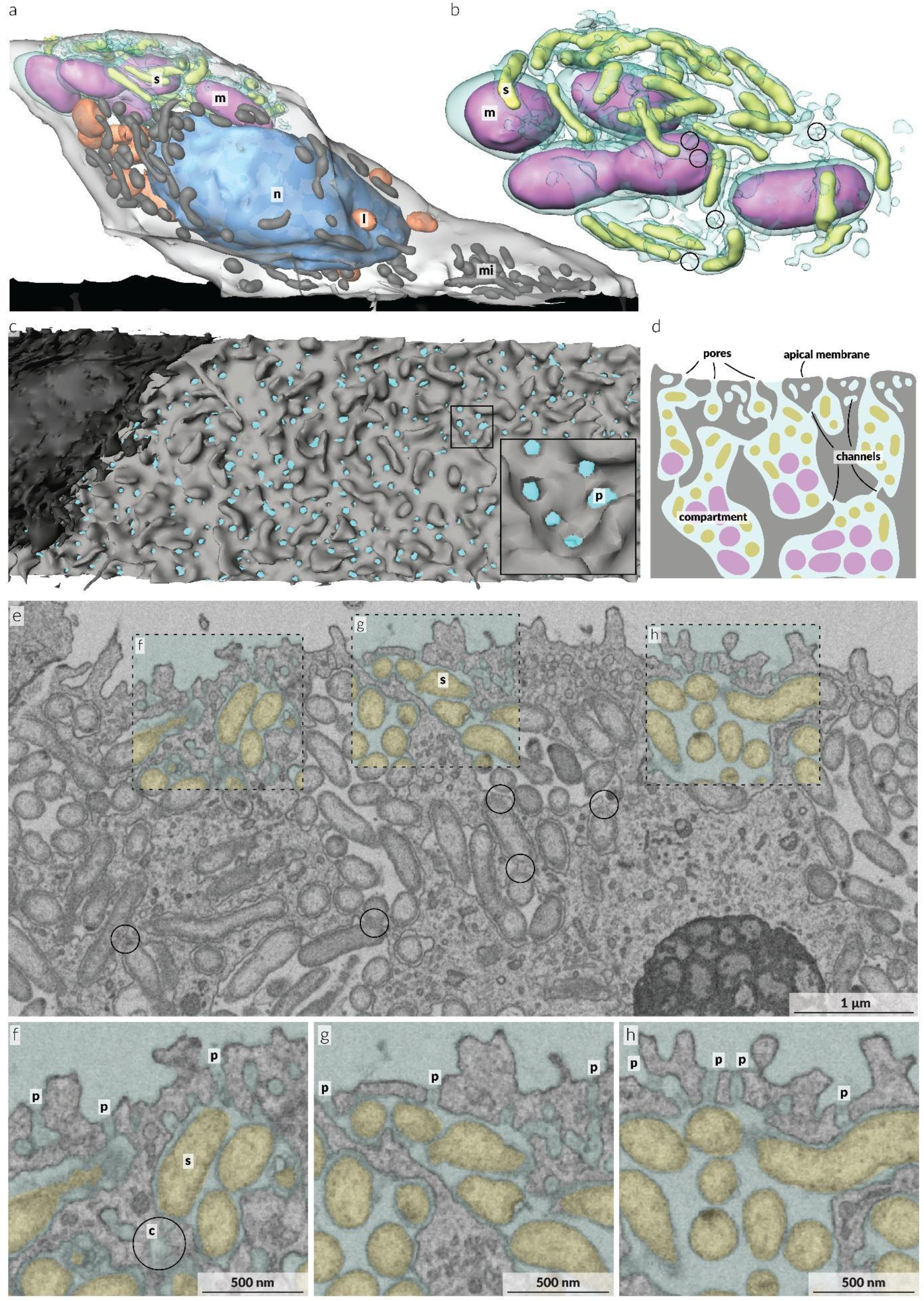
Extracellular endosymbionts of *B. puteoserpentis* are connected to the exterior via a complex channel system. 3D segmentation of a FIB-SEM scan (8 nm voxel size) depicts an entire *B. puteoserpentis* bacteriocyte, harboring both sulfur- (yellow) and methane-oxidizing symbionts (magenta) (a). A detailed zoom-in of the apical part of the bacteriocyte, specifically highlighting the symbionts and the channel system (transparent blue), shows multiple connections between bacterial compartments (black circles) (b). Top view onto the bacteriocyte showing the distributions of pores (light blue) on the apical membrane (c). Schematic illustration of a bacteriocyte introducing terms we use in this study to describe the key phenotypic structures (d). An overview of one section of a *B. puteoserpentis* gill epithelial cell shows the channel system interconnected at several points (black circles) (e). Insets of the overview depict multiple pores on the apical membrane highlighting the connection of the channel system to the outside (f-h). Abbreviations: c channel/channel system (light blue), l lysosome (orange), m methane-oxidiser (magenta), mi mitochondrium (grey), n nucleus (blue). p pore (light blue), s sulfur-oxidiser (yellow).

To resolve how this compartment communicates with the exterior, we acquired a high-resolution FIB-SEM dataset of the apical bacteriocyte region at 5 nm isotropic voxel size (**Figure 1 c)**. This revealed multiple discrete openings in the apical membrane, through which the channel network connected to the external environment (**Figure 1 c-h**). We refer to the enlarged lumenal regions containing symbionts as compartments, the membrane invaginations connecting these regions as channels, and the discrete apical openings of these channels as pores (**Figure 1 d**). Within a 4 μm² area of the bacteriocyte surface, we identified 48 pores. Based on this density and an average apical surface area of approximately 400 μm², we estimate that an individual bacteriocyte contains approximately 4800 pores. The pores were substantially smaller than the symbionts themselves, with a mean diameter of 120.9 ± 33.75 nm (n = 52), compared with approximately 303 ± 51.69 nm for sulfur-oxidizing symbionts (n = 21) and 1063 ± 92.37 nm for methane-oxidizing symbionts (n = 20), indicating that these openings are too narrow for intact symbionts to pass through.

While most channels connect directly to the apical surface, some also extended laterally at the basolateral surface of bacteriocytes (**Figure S 1**). In several cases, channels originating in adjacent cells entered the reconstructed bacteriocyte, indicating physical continuity between channel systems of neighboring host cells.

To test whether the symbiont-containing compartment is continuous with the external environment or enclosed within the host cell, we assessed membrane accessibility using ruthenium red staining (**Figure 2**). Ruthenium red is a highly charged dye that does not penetrate intact, fixed biological membranes and therefore accumulates only on membrane surfaces accessible from the extracellular space (Luft, 1971a, 1971b). In bacteriocytes, ruthenium red staining was detected on the apical plasma membrane and extended through the channel system into the compartments surrounding the symbionts (**Figure 2 a-c**). Electron-dense staining was present along channel membranes, within the compartments, and on the outer membranes of symbionts, while the host cytosol remained unstained (**Figure 2 b, c**). As controls, neighboring non-symbiotic intercalary cells, which lack membrane invaginations, showed ruthenium red staining restricted to the apical membrane, microvilli, and cilia, with no intracellular signal. Unstained bacteriocytes likewise lacked electron-dense staining within pores or channels (**Figure 2 e; Fig. S4**). The absence of cytosolic staining in both bacteriocytes and ciliated edge cells indicates that membrane integrity was preserved during fixation and staining. Together, these observations show that symbionts in adult *B. puteoserpentis* bacteriocytes reside in an extracellular compartment that is continuous with the external environment through pores and channels, while remaining physically separated from the host cytosol by intact host membranes.

**Figure 2:**
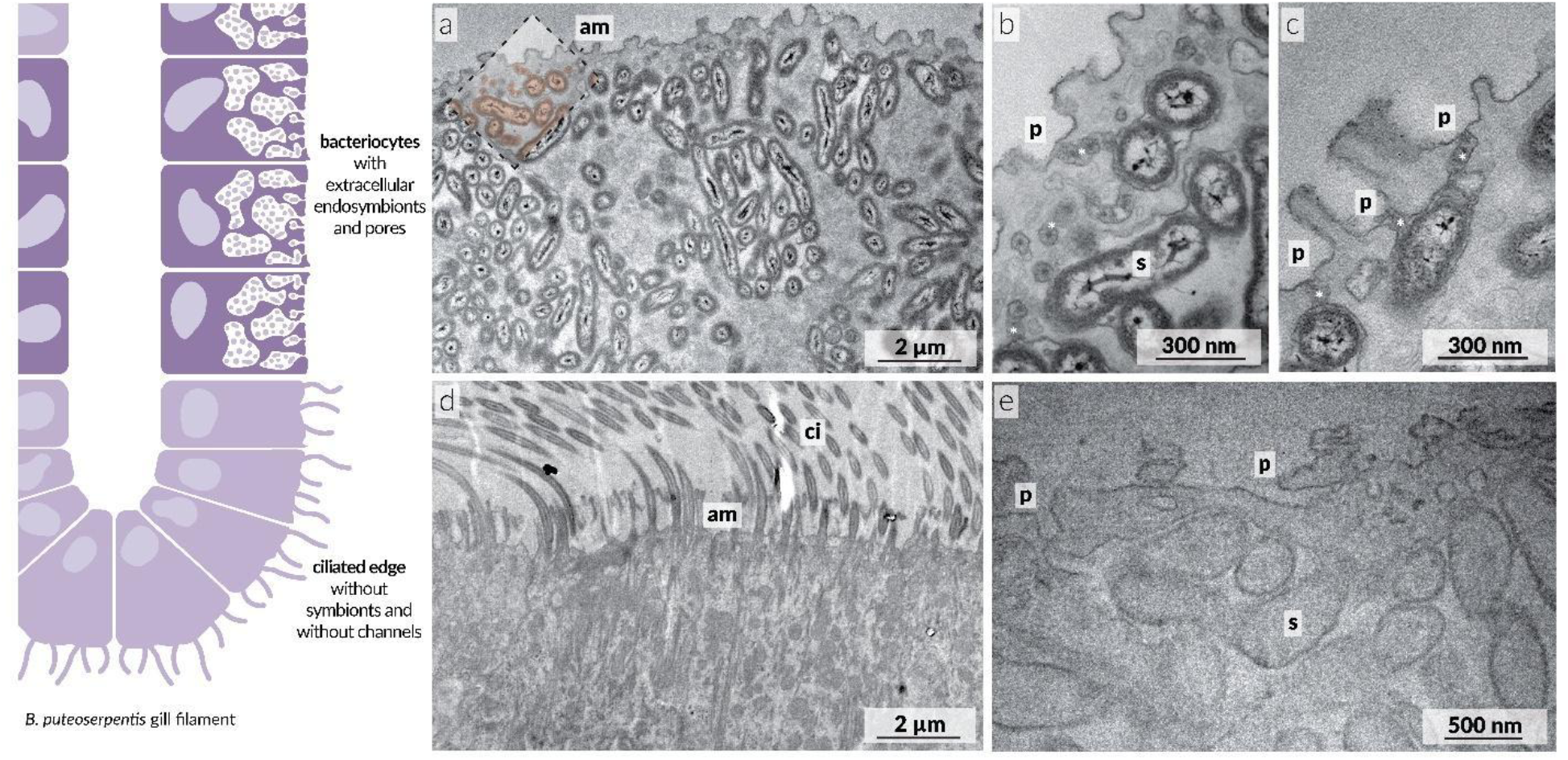
**Ruthenium red staining shows that the bacterial compartments in *B. puteoserpentis* are open to the external environment**. TEM images showing sections of different ruthenium red stained parts of the gill filament (illustration): one bacteriocyte with the extracellular symbionts and the channel system (a) and one cell from the ciliated edge lacking symbionts and channels (d). Close-ups of the bacteriocyte (b, c) shows ruthenium red stain on the symbionts, in the channel system and on the apical cell membrane entering through the pores (asterisks). An unstained close-up of an bacteriocyte (e) shows no signal inside the pores or channels. More negative controls are shown in Figure S 4. Abbreviations: am apical membrane, c channel, ci cilia, mv microvilli, p pore, s sulfur oxidizer.

### The extracellular compartment expands the host-symbiont interface and spatially organizes symbionts

Because the symbiont-containing lumen is formed by invaginations of the apical plasma membrane, we next asked to what extent this architecture expands the host membrane surface available for interactions with symbionts and the external environment. Using the high-resolution 5nm FIB-SEM dataset, we segmented the apical plasma membrane, including all symbiont-containing compartments and channels. This reconstruction represents the actual apical membrane geometry of a bacteriocyte harboring extracellular symbionts and serves as the reference. We then generated *in silico* a simplified surface in which the subapical invaginations were virtually removed and the channels were closed, approximating the apical geometry of a cell lacking such a compartment-channel system (**Figure S 2**).

Comparing these two reconstructions showed that the compartment-channel architecture increased the apical membrane surface area by approximately 3.5-fold within the reconstructed region. Since this dataset encompassed only the apical portion of the bacteriocyte, the total surface enlargement across the entire cell is likely greater. Based on an average bacteriocyte volume of approximately 4000 μm³, we estimate that the total surface area of an average *B. puteoserpentis* gill bacteriocyte is at least 6.5-fold larger than that of an equivalent cell lacking this extracellular compartment architecture. Thus, the extracellular localization of symbionts is coupled to a substantial expansion of the host membrane interface.

Within this shared extracellular compartment, sulfur-oxidizing and methane-oxidizing symbionts showed a consistent spatial pattern. Sulfur-oxidizing symbionts were preferentially located closer to the apical plasma membrane, whereas methane-oxidizing symbionts occupied more basal regions of the compartment (**Figure 1 a, b**). This stratification is consistent with earlier two-dimensional ultrastructural observations (Duperron et al., 2006), but our three-dimensional reconstructions show that both symbiont types occupy a shared extracellular lumen rather than separate intracellular vacuoles. In addition to bacteriocytes containing both symbiont types, we identified less abundant bacteriocytes that exclusively contained sulfur-oxidizing symbionts (**Figure 1 c, Figure S 3, Supplementary Note 1**).

### Extracellular endosymbiosis is widespread among deep-sea mussels

Having established that *B. puteoserpentis* symbionts reside in an open extracellular compartment, we next asked whether this architecture is unique to this species or represents a broader cellular organization among deep-sea mussels. Because full three-dimensional reconstructions were not feasible across all species, we used the diagnostic features identified by FIB-SEM in *B. puteoserpentis* as a reference framework for comparative transmission electron microscopy (TEM). These features included (i) a continuous extracellular compartment formed by invaginations of the apical plasma membrane, (ii) channels interconnecting lumenal regions, (iii) discrete pores opening these channels to the external environment, and (iv) physical separation of symbionts from the host cytosol by intact membranes. Using this feature-based approach, we examined gill bacteriocytes from seven additional bathymodioline species representing three clades: *B. azoricus*, *B. brooksi*, *B. heckerae*, *Gigantidas gladius*, *Gigantidas childressi*, “*Nipponiomodiolus” manusensis* (*B. manusensis*), and *Vulcanidas insolatus*. In five species, *B. azoricus*, *B. brooksi*, *B. heckerae*, *G. gladius*, and *V. insolatus*, symbionts were consistently located within membrane-bounded compartments connected to the external environment by apical pores (**Figure 3**). Channels interconnecting adjacent lumenal regions were frequently observed, and symbionts were separated from the host cytosol by intact membranes. Although compartment size, channel diameter, and the number of symbionts per compartment varied among species, the overall architecture closely resembled that observed in *B. puteoserpentis*. These observations indicate that extracellular endosymbiosis is widespread among bathymodioline mussels.

**Figure 3:**
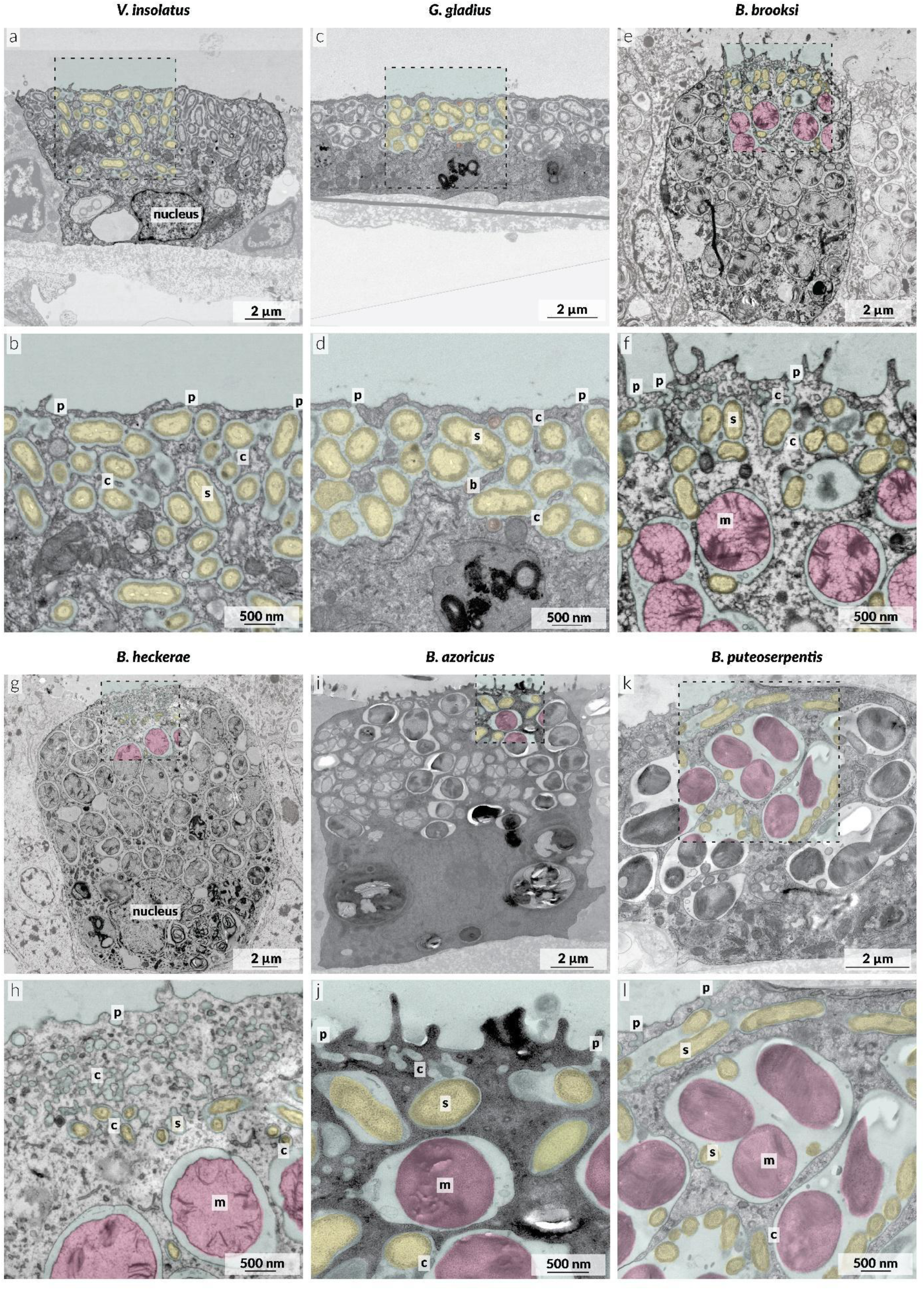
Extracellular endosymbiotic lifestyle is prevalent across deep-sea mussels. TEM images showing the extracellular lifestyle of symbionts across hosts from three clades (Vulcanidas, Gigantidas, Bathymodiolus). Hosts harbor sulfur-oxidizing symbionts, as in *V. insolatus* (a, b) and *G. gladius* (c, d), or both sulfur- and methane-oxidizing symbionts, as in *B. brooksi* (e, f), *B. heckerae* (g, h), *B. azoricus* (i, j), and *B. puteoserpentis* (k, l). Bacteriocytes are highlighted with white false coloring in the surrounding area in the overview images (a, c, e, g, i, k). Insets of the overview (b, d, f, h, j, l) were chosen based on areas of comparable size showing channels and pores, and are falsely colored to highlight sulfur- (yellow) and methane (magenta) oxidizers, other bacteria (in *G. gladius*: orange), and the channel system connected to the outside (light blue). Abbreviations: b bacterium, c channel, m methane oxidizer, p pore, s sulfur oxidizer.

Morphometric measurements further supported this classification. Across all examined species with extracellular endosymbionts, the pores and channels were significantly smaller than both the sulfur-oxidizing and methane-oxidizing symbionts, even though the absolute dimensions of these structures varied between species (Kruskal-Wallis χ² = 47.8, df = 3, p < 0.0001; pairwise Wilcoxon tests with Benjamini-Hochberg correction; **Figure S 5**). Re-examination of published TEM datasets revealed the same combination of apical pores, interconnecting channels, and continuous lumenal compartments in *B. septemdierum* (reported in earlier literature as *B. brevior*) and *B. thermophilus*, species previously described as harboring intracellular symbionts (LePennec et al., 1988; Distel et al., 1995; Dubilier et al., 1998). These observations suggest that extracellular endosymbiosis has been underrecognized in deep-sea mussels.

Not all bathymodioline symbioses conformed to this compartment-channel architecture. In *N. manusensis*, sulfur-oxidizing symbionts were located on the apical surface of gill epithelial cells, positioned between putative microvilli and within broad apical membrane invaginations (**Figure 4 a-c**). These invaginations differed morphologically from the compartment-channel architecture observed in *Bathymodiolus*, *Gigantidas*, and *Vulcanidas*, as they had broad openings to the exterior, lacked enclosed channels and pores, and did not form continuous lumenal compartments (**Figure 3**). The rod-shaped symbionts frequently contacted the host membrane at one pole, and some were connected to the host membrane by tubular extensions of the bacterial outer membrane (**Figure 4 f-i**). Filamentous structures also connected symbionts either to the host membrane or to neighboring bacteria (**Figure 4 f, h, i**). These features indicate that the sulfur-oxidizing symbionts of *N. manusensis* are ectosymbionts associated with the apical surface of gill epithelial cells. Published ultrastructural data indicate similar ectosymbiotic arrangements in *N. aduloides* and two *Idas* species (Lorion et al., 2013).

**Figure 4:**
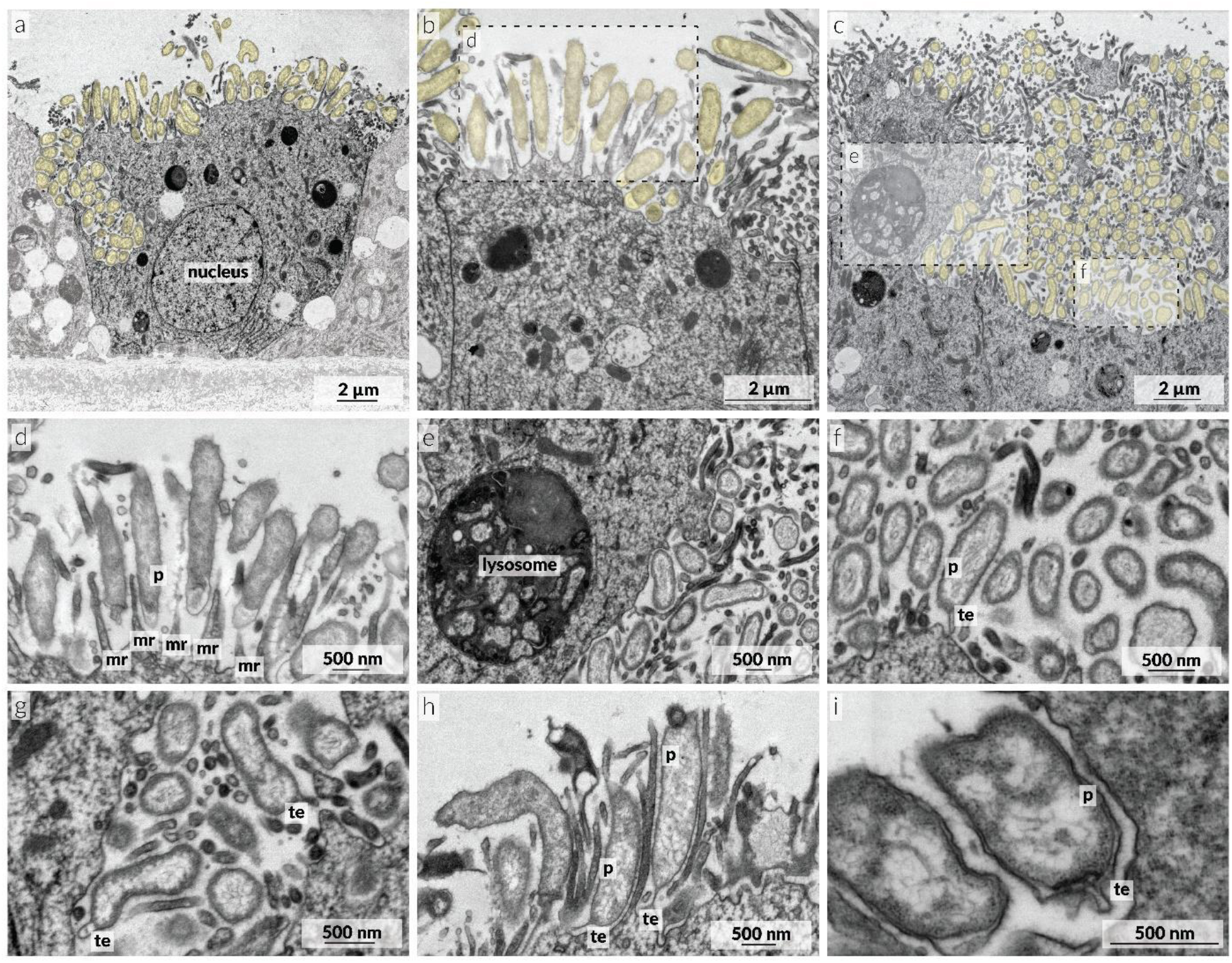
Symbionts of *N. manusensis* reside extracellularly on the apical cell membrane as ectosymbionts. TEM images showing the ectosymbiotic lifestyle of *N. manusensis* symbionts on multiple bacteriocytes. Overview images (a, b, c) show that sulfur-oxidising symbionts (yellow) sit on the apical membrane of the gill cell putatively between microvilli. They reside on a layer on top of the membrane between membrane ruffles (d) and in big invaginations. Although residing extracellularly, lysosomes containing symbiont-like material are observed (e). The symbionts seem to connect to the host membrane via tubular extensions from one pole (f, g, h, i) and potentially via pili from their lateral sides (f, h, i). Abbreviations: mr membrane ruffle, p pili, te tubular extension.

In contrast, *G. childressi*, which hosts only methane-oxidizing symbionts, showed an organization consistent with intracellular localization. Symbionts were confined to membrane-bound vacuoles within the cytosol of gill epithelial cells (**Figure S 6**). In all examined sections, vacuoles were enclosed by host membranes and showed no continuity with the apical plasma membrane or the external environment. We did not observe pores at the apical membrane, channels connecting to either the apical membrane or symbiont-containing vacuoles, or lumenal continuity between vacuoles and the extracellular space. Individual vacuoles contained one or several symbionts and were distributed throughout the bacteriocyte cytoplasm, consistent with earlier ultrastructural descriptions of methane-oxidizing symbioses in bathymodioline mussels (Barry et al., 2002; Cavanaugh et al., 1987; Childress et al., 1986). Together, our comparative analyses show that closely related deep-sea mussels host chemosynthetic bacteria in three distinct cellular configurations: ectosymbiotic, extracellular endosymbiotic, and intracellular endosymbiotic.

### Symbiont metabolic composition tracks cellular localization

To examine whether cellular architecture was associated with host phylogeny, habitat, geographic distribution, or symbiont composition, we mapped the observed symbiont localization patterns onto a host phylogeny reconstructed using six mitochondrial and nuclear genes (COI, NADH4, 16S rRNA, 18S rRNA, 28S rRNA, and histone H3; **Figure 5**). Several deeper nodes showed weak support, reflecting ongoing uncertainty in bathymodioline phylogenetics (Altamia et al., 2024; Lin et al., 2022; Liu et al., 2018; Lorion et al., 2013; Xu et al., 2019). Nevertheless, we found no consistent relationship between cellular architecture and host phylogeny, habitat, or geographic distribution. Closely related species differed in symbiont localization, while similar cellular architectures were observed in distantly related hosts.

**Figure 5:**
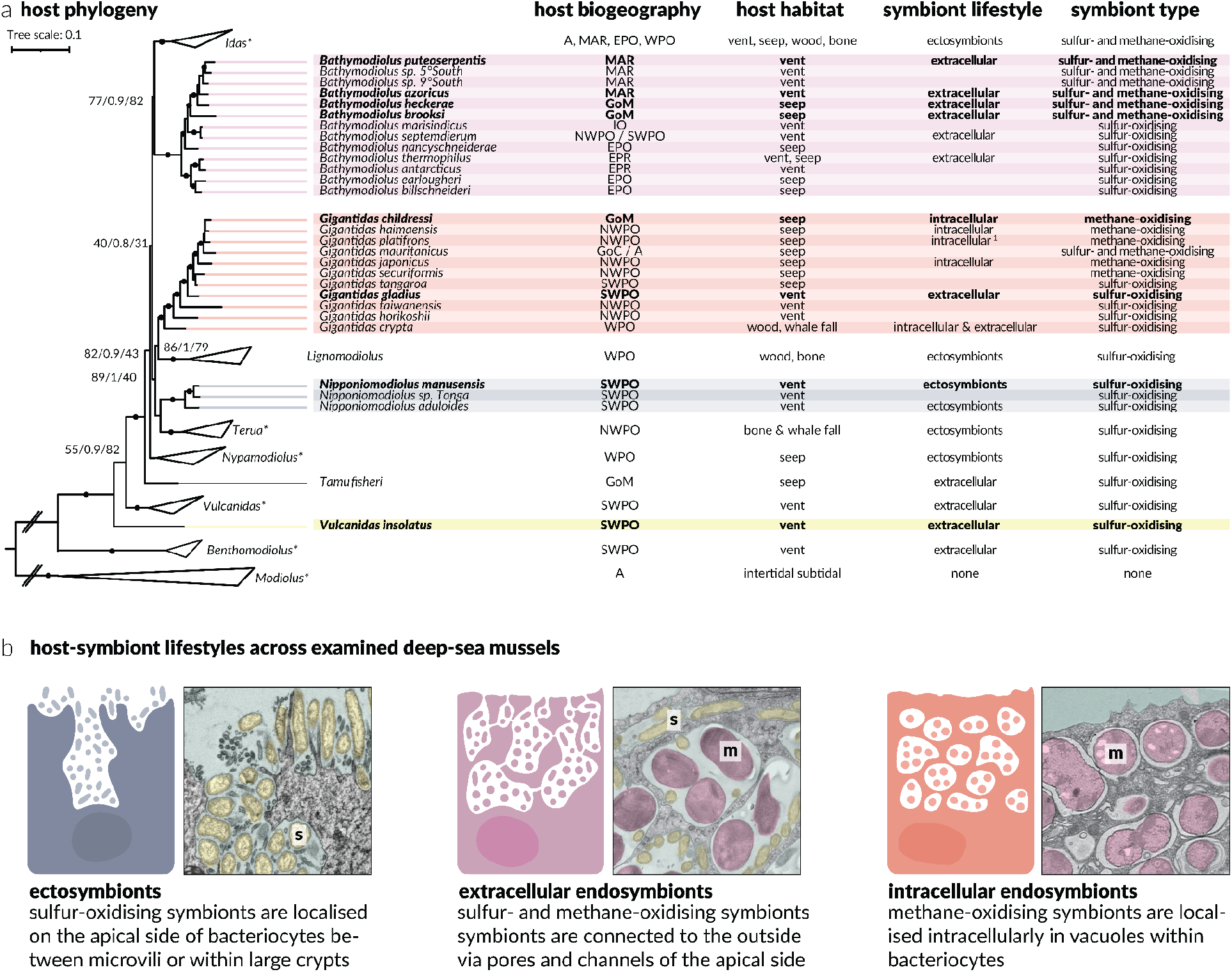
Symbiont localization tracks symbiont metabolic composition in deep-sea mussels. Host phylogeny (a) was compared with host biogeography, habitat, and symbiont type to investigate the evolution of symbiotic lifestyles (b) in deep-sea mussels. Maximum-likelihood phylogeny of deep-sea mussels reconstructed from a concatenated dataset of six genes, including three mitochondrial markers (COI, NADH4, and 16S rRNA) and three nuclear markers (18S rRNA, 28S rRNA, and Histone H3). The tree was inferred using IQ-TREE2 under a partitioned analysis, with the best-fit substitution model for each partition selected using ModelFinder (MFP). Branch support was assessed using SH-aLRT tests (1,000 replicates), approximate Bayes support (aBayes), and ultrafast bootstrap approximation (UFboot; 1,000 replicates). *Modiolus modiolus* was used as the outgroup. Nodes with strong support (SH-aLRT ≥ 80% and UFboot ≥ 95%) are indicated by black dots. For all other nodes, support values are shown as SH-aLRT/aBayes/UFboot. Species shown in bold are supported by transmission electron microscopy (TEM) observations from this study. Species not shown in bold were classified from published ultrastructural descriptions or annotations. Colored clades highlight the phylogenetic placement of the species examined in this study and their closely related taxa. Clades marked with an asterisk (*) have been collapsed for visualization purposes; the taxa shown are representative and do not necessarily include all known species within those lineages. Localizations marked with (1) are based on adult TEM evidence, whereas a recent study of plantigrade-stage mussels reported connected compartments and symbionts exposed to the external environment (Zhong et al., 2025). Likewise, the symbiont lifestyles and symbiont types indicated for each clade are based on currently available data and may not reflect the full diversity of lifestyles or symbiont associations present across all species within a given clade. Abbreviations: A, Atlantic Ocean; MAR, Mid-Atlantic Ridge; EPO, East Pacific Ocean; WPO, West Pacific Ocean; NWPO, Northwest Pacific Ocean; SWPO, Southwest Pacific Ocean; GoM, Gulf of Mexico; IO, Indian Ocean; EPR, East Pacific Rise; and GoC, Gulf of Cádiz; s, sulfur-oxidising symbiont; m, methane-oxidising symbiont.

In contrast, we observed a clearer association between cellular architecture and symbiont composition. All species harboring sulfur-oxidizing symbionts, either as the main symbiont or together with methane-oxidizing symbionts, showed extracellular localization. This included symbionts associated with the cell surface in *N. manusensis* and symbionts located in compartments connected to the exterior through pores in the other examined species. In contrast, *G. childressi*, the only species in our primary dataset harboring exclusively methane-oxidizing symbionts, contained symbionts within membrane-bounded vacuoles without detectable connections to the exterior, consistent with intracellular localization. These observations indicate that extracellular localization was consistently associated with the presence of sulfur-oxidizing symbionts in the species examined, although symbiont composition did not distinguish between surface-associated and more deeply embedded extracellular arrangements.

We considered observations from the literature separately, as differences in sample preservation, imaging resolution, and sectioning can affect the interpretation of symbiont localization. In particular, Zhong et al. (2025) reported methane-oxidizing symbionts in *G. platifrons* that were exposed to the external environment, contrasting with the intracellular, membrane-bounded vacuoles observed in *G. childressi*. Neither Zhong et al. (2025), nor our analysis of the published data of G. *platifrons*, identified apical pores as observed in the extracellular arrangements described here. Thus, although the observations in *G. platifrons* indicate that methane-oxidizing symbionts are not necessarily restricted to intracellular compartments, it remains unclear whether their localization represents the same type of extracellular association observed in our study. As the study focused on the early plantigrade life stage, during which bacteriocytes occur throughout most epithelial tissues (Franke et al., 2021; Zhong et al., 2025), the observed methane-oxidizing symbionts exposed to the environment could also represent environmental bacteria undergoing uptake by host cells. Together, these observations suggest that methane-oxidizing symbionts may occur in distinct cellular arrangements, highlighting the possibility of additional variation in symbiont localization among bathymodioline mussels.

### Lysosomes across symbiont localization modes

Lysosomal digestion is considered an important route by which bathymodioline mussels obtain nutrition from intracellular symbionts. We therefore asked whether lysosomal compartments are also present in *B. puteoserpentis*, which harbors extracellular endosymbionts, and *N. manusensis*, which harbors ectosymbiotic sulfur-oxidizing symbionts, and these observations with *G. childressi*, which harbors intracellular methane-oxidizing symbionts (**Figure 4e**, **Figure S 6**, **S 7**).

Across all symbiotic lifestyles examined, lysosomes were consistently observed in gill epithelial cells. Lysosomes were typically enriched toward the basal region of bacteriocytes, but were also observed throughout the cytoplasm in some cells. In *B. puteoserpentis* bacteriocytes harboring both sulfur-oxidizing and methane-oxidizing symbionts, lysosomes were generally round and contained densely membranous internal structures (**Figure S 7a**). In contrast, lysosomes in *B. puteoserpentis* bacteriocytes that exclusively harbored sulfur-oxidizing symbionts appeared more homogeneous and highly electron-dense (**Figure S 7b**). Similar homogeneous, electron-dense lysosomes were observed in gill epithelial cells of *N. manusensis* (**Figure 4e**), consistent with the presence of sulfur-oxidizing symbionts in this species. In *G. childressi*, lysosomes resembled those observed in *B. puteoserpentis* bacteriocytes containing both sulfur- and methane-oxidizing symbionts and contained densely membranous internal structures (**Figure S 7 a,d**).

In several cases, lysosomes contained structures morphologically consistent with degraded bacteria, in agreement with previous reports of lysosomal processing of symbionts in bathymodioline mussels (Childress et al. 1986; Cavanaugh et al. 1987; Barry et al. 2002). These observations indicate that lysosomal compartments containing symbiont-like material occur across intracellular, extracellular endosymbiotic, and ectosymbiotic associations. However, because ultrastructural analyses provide only static snapshots, these data do not resolve when or how extracellular symbionts, or symbiont-derived material, are internalized for lysosomal processing.

## Discussion

Our analyses broadened the comparative evidence for externally accessible symbiont compartments in bathymodioline mussels. These associations have long been described primarily as intracellular, with chemosynthetic bacteria enclosed in host-derived vacuoles within gill bacteriocytes (Cavanaugh et al., 1987; Distel et al., 1995; Kochevar et al., 1992). Using 3D FIB-SEM, ruthenium red staining, and comparative TEM, we show that this model does not capture the full diversity of symbiont localization in deep-sea mussels. In *B. puteoserpentis*, sulfur- and methane-oxidizing symbionts occupy a continuous extracellular compartment that is connected to the external environment through pores and channels while remaining separated from the host cytosol. Similar extracellular architectures occur across several bathymodioline lineages, whereas *N. manusensis* harbors ectosymbiotic sulfur-oxidizing symbionts and *G. childressi*, which harbors exclusively methane-oxidizing symbionts, retains the classical intracellular vacuolar organization. Together, these findings show that bathymodioline mussels host chemosynthetic bacteria in at least three cellular configurations, ectosymbiotic, extracellular endosymbiotic, and intracellular endosymbiotic, and that these configurations track symbiont metabolic composition more closely than host phylogeny, habitat, or biogeography.

### The bacteriocyte as a shared extracellular habitat

The continuous extracellular compartment we reconstruct refines how bathymodioline bacteriocytes should be interpreted at the cellular level. In classical descriptions of intracellular mussel symbioses, symbionts are enclosed within host-derived vacuoles in the bacteriocyte cytoplasm, often as individual bacteria or small bacterial groups (Cavanaugh et al., 1987; Distel et al., 1995; Duperron et al., 2008; Kochevar et al., 1992). By contrast, in *B. puteoserpentis* and several other bathymodioline mussels, multiple symbionts occupy a continuous lumen that is topologically extracellular but embedded within the host cell. This arrangement creates an expanded host-symbiont interface while exposing co-resident bacteria to a shared microenvironment.

This architecture also provides a new framework for interpreting symbiont organization within individual bacteriocytes. In *B. septemdierum*, single bacteriocytes can be dominated by one symbiont genotype even though multiple symbiont variants occur across the gill, suggesting that population structure can emerge at the level of individual host cells (Ikuta et al., 2021). A continuous extracellular compartment could contribute in several, distinguishable ways. Early colonization may involve simultaneous uptake of multiple symbiont strains: in *B. septemdierum*, early bacteriocytes harbor genetically mixed symbiont populations that are remodeled during development (Yuasa et al., 2026). A mature bacteriocyte dominated by one genotype therefore does not prove that colonization started with a single founder cell, since it could also reflect acquisition of a small number of founding cells, strain competition within the shared lumen, host-mediated sorting, or a later purification step. Because co-resident symbionts in the compartment we reconstruct are not separated into individual vacuoles, different genotypes within the same bacteriocyte would occupy the same host-defined niche, where direct competition, metabolic interactions, or differential growth could reinforce genotype dominance. These possibilities remain to be tested directly, but they illustrate how compartment topology could shape symbiont population structure.

More broadly, the compartment-channel architecture shifts bacteriocytes from being viewed as collections of isolated symbiont-containing vacuoles (Cavanaugh et al., 1987; Distel et al., 1995) to structured host-derived habitats. In such habitats, host membranes define the physical boundaries of the symbiosis, while pores and channels maintain continuity with the external environment. This topology may combine advantages of both intracellular and extracellular localization: symbionts remain physically confined within host-defined cellular compartments, preserving host control over their position and density (Chomicki et al., 2020; Fronk & Sachs, 2022), while the symbiont-containing lumen retains access to the external environment, potentially reducing the transport and waste-removal demands of fully intracellular housing (Childress & Girguis, 2011; Ponnudurai et al., 2017).

### Cellular constraints of sulfur oxidation

The association between sulfur-oxidizing symbionts and extracellular localization raises the possibility that cellular architecture is related to the physiological requirements of sulfur oxidation. Sulfur-oxidizing symbionts depend on access to reduced sulfur compounds, such as sulfide or thiosulfate (Ponnudurai et al., 2017). The transport and metabolism of these compounds present several challenges for the host, as reduced sulfur species can be toxic to host tissues, while thiosulfate and sulfate are charged molecules whose movement across membranes depends on transport processes (Childress & Girguis, 2011; Fisher et al., 1988; Ponnudurai et al., 2017, 2020). Sulfur oxidation can also contribute to acid-base imbalances through the production of proton equivalents, requiring mechanisms for pH regulation (Childress & Girguis, 2011; Girguis et al., 2002). In fully intracellular sulfur-oxidizing symbioses, such as those of some vesicomyid clams and tubeworms, host and symbiont membranes must therefore mediate the delivery, detoxification, export, and acid-base consequences of these compounds across multiple cellular barriers (Childress & Girguis, 2011; Duperron et al., 2013; Kuwahara et al., 2007).

The compartment-channel architecture observed here could partially reduce this barrier problem. In *B. puteoserpentis* and other extracellularly symbiotic bathymodioline mussels, sulfur-oxidizing symbionts remain separated from the host cytosol but are housed in a lumen that is continuous with the external environment through pores and channels. The pores are too narrow for intact symbionts to pass through, but they open the symbiont-containing compartment to the surrounding medium. This topology could provide a route for soluble substrates, waste products, and proton equivalents to exchange with the external medium without requiring each flux to pass across multiple host membranes (Childress & Girguis, 2011; Girguis et al., 2002). Although we do not directly measure metabolite transport, pH, or fluid exchange, the semi-open architecture provides a plausible route for small-molecule exchange while maintaining bacterial confinement within host-defined compartments. Methane-oxidizing symbionts face different transport constraints (Hanson & Hanson, 1996). Methane is a small uncharged molecule that diffuses readily across biological membranes, and methane-oxidizing bacteria process intermediates such as methanol and formaldehyde intracellularly (Childress & Girguis, 2011; Hanson & Hanson, 1996). Within our sampled material, the methane-only symbiosis in *G. childressi* showed a fully intracellular vacuolar organization, whereas mussels containing sulfur-oxidizing symbionts showed extracellular endosymbiotic or ectosymbiotic architectures. This contrast however may not be generalized to all methanotrophic mussels, since connected compartments have also been reconstructed in the plantigrade stage of *G. platifrons*, with some symbionts having access to the exterior (Zhong et al., 2025). Therefore, species, developmental stage, and tissue type might need to be considered alongside symbiont metabolism. Still, extracellular localization may be particularly compatible with the chemical demands of sulfur oxidation, while intracellular localization may remain compatible with methane-only symbioses.

### Architecture of the pore-channel system

Our ultrastructural analyses indicate that bathymodioline pores are stable membrane-lined extensions of the host apical surface rather than simple membrane discontinuities. In *Bathymodiolus*, these invaginations extended from the apical surface into an interconnected channel system surrounding the symbiont-containing lumen (Figure 1d-h; Figure 2a-c). Ruthenium red staining confirmed that these invaginations are accessible from the external environment while separated from the host cytosol, supporting the interpretation that the pore-channel system is an open extracellular architecture rather than a set of closed intracellular vacuoles (Figure 2a-e; Figure S4). The abundance of pores, their consistent morphology, and their occurrence across multiple bathymodioline species further indicate that they are persistent features of bacteriocyte architecture (Figure 1d-h; Figure 3; Figure S5).

The dimensions and topology of these structures are more consistent with host membrane remodeling than with bacterial membrane disruption. Bacterial pore-forming toxins and secretion-system-associated pores are generally nanoscale structures used for membrane permeabilization, intoxication, or effector delivery (Peraro & Van Der Goot, 2016; Ulhuq & Mariano, 2022). By contrast, *Bathymodiolus* pores are approximately 120 nm in diameter, occur at high density, with an estimated ∼4800 pores per bacteriocyte, and are integrated into a continuous host membrane system (Figure 1d-h). Their dimensions overlap with eukaryotic membrane structures such as caveolae, clathrin-coated pits, CLIC/GEEC tubules, ESCRT-mediated buds, and skeletal muscle T-tubules, which generate plasma membrane invaginations or tubules in a comparable size range (Hansen & Nichols, 2009; Matthaeus et al., 2022; Matthaeus & Taraska, 2021, Jayasinghe & Launikonis, 2013). Notably, measurements across extracellularly symbiotic bathymodioline mussels revealed a median pore diameter of approximately 85 nm (Figure S5), placing these structures within the size range of several eukaryotic plasma-membrane invaginations. Together with their stable continuity with the plasma membrane and dense clustering at the cell surface, these features suggest that pore formation may involve regulated host membrane remodeling, although the underlying molecular machinery remains unknown.

Comparable semi-open symbiont niches have been described in other host-microbe associations. In provannid snails, narrow ducts connect symbiont-containing vacuoles to seawater, and in the thyasirid clam *Maorithyas hadalis*, bacteriocyte compartments open to the external environment through pores (Borowski et al., 2002; Dufour, 2005; Fujiwara et al., 2001; Windoffer & Giere, 1997). Semi-open cellular architectures also occur outside bivalves, including sponge pocket cells that harbor bacteria in cavities continuous with the mesohyl and the amoeba *Anaeramoeba*, in which sulfate-reducing bacterial symbionts occupy an interconnected host membrane network connected to the plasma membrane (Carrier et al., 2022; Jerlström-Hultqvist et al., 2024; Maldonado, 2007).

These examples place bathymodioline pores within a broader set of host architectures that retain symbionts in defined spaces while maintaining contact with an extracellular milieu. Together, these observations support the interpretation that bathymodioline pores are host-derived architectural specializations that maintain symbionts in semi-open compartments. This organization combines two otherwise opposing requirements: symbionts remain physically confined within host-defined cellular niches, yet the symbiont-containing lumen retains access to the external environment. In bathymodioline mussels, this produces a cellular organization that is neither fully intracellular nor simply ectosymbiotic, but instead represents an extracellular endosymbiosis embedded within individual host cells.

### Hidden diversity in symbiont localization

Extracellular endosymbiosis in bathymodioline mussels has likely been underrecognized because conventional TEM captures only two-dimensional sections through complex three-dimensional membrane systems (except: Ikuta et al., 2021). In a single thin section, a continuous extracellular lumen can resemble a set of closed intracellular vacuoles, and pores or channel openings can be interpreted as transient uptake profiles rather than stable architectural features (Ikuta et al., 2021). This may explain why several bathymodioline species were historically described as harboring intracellular symbionts, even though published images appear to show apical pores, interconnecting channels, or continuous lumenal compartments (Cavanaugh et al., 1987; Distel et al., 1995; Duperron et al., 2008; Endow & Ohta, 1989; Kochevar et al., 1992).

This reinterpretation places bathymodioline mussels among the more flexible chemosynthetic bivalve systems. In several other chemosynthetic bivalve lineages, including lucinids, vesicomyids, and solemyids, sulfur-oxidizing symbionts are generally described as intracellular and enclosed within vacuoles of gill bacteriocytes (Caro et al., 2007; Duperron et al., 2013; Fiala-Medioni & Metivier, 1986; Krueger et al., 1996; Krueger & Cavanaugh, 1997; Kuwahara et al., 2007; Lechaire et al., 2008). By contrast, thyasirids show greater variability, including extracellular symbionts located among apical microvilli and semi-open bacteriocyte compartments in *Maorithyas hadalis* that open to seawater through pores (Dufour, 2005; Duperron et al., 2013; Fujiwara et al., 2001; Passos et al., 2007).

Bathymodioline mussels now appear similarly diverse, with ectosymbiotic, extracellular endosymbiotic, and intracellular endosymbiotic configurations occurring within the group. The architecture observed in *N. manusensis* raises the possibility that surface-associated and deeply embedded extracellular symbioses represent different degrees of symbiont enclosure by host membranes. In *N. manusensis*, symbionts occupy broad apical invaginations and spaces between putative microvilli, providing partial enclosure while retaining extensive exposure to seawater. These arrangements suggest a possible morphological route by which deeper invagination and elaboration of host membrane projections could generate increasingly enclosed symbiont-containing spaces, with access to the exterior restricted to narrow openings. The pore-connected architecture of *B. puteoserpentis* could represent a more extensively enclosed configuration along such a structural continuum, with the symbionts remaining topologically extracellular.

This diversity suggests that symbiont localization is evolutionarily flexible in deep-sea mussels and that cellular architecture can differ among closely related species, consistent with flexibility in both localization and its association with symbiont metabolism.

## Conclusion

Taken together, our findings broaden the comparative evidence for externally accessible symbiont compartments in deep-sea mussels and characterize their organization in a dual sulfur- and methane-oxidizing system. Bathymodioline mussels do not rely on a single intracellular strategy but instead organize chemosynthetic bacteria into distinct host-associated cellular niches: ectosymbiotic, extracellular endosymbiotic, and intracellular endosymbiotic. The widespread occurrence of pore-connected extracellular yet internal compartments suggests that host cellular architecture can evolve to balance two competing demands of symbiosis: retaining microbial partners within host-defined niches while maintaining access to exchanges with the environment. In bathymodioline mussels, this balance is achieved through a semi-open extracellular compartment embedded within individual bacteriocytes.

This organization is particularly associated with sulfur-oxidizing symbioses, raising the possibility that symbiont metabolism can influence the cellular architecture of animal-microbe partnerships. More broadly, these findings show that the boundary between intracellular and extracellular symbiosis is not fixed, but can be remodeled by host cells to meet the ecological and metabolic demands of symbiotic life.

## Methods

### Sampling and fixation

For the image analyses, all deep-sea mussels were collected from the sea floor using remotely operated vehicles. This study included eight species from the Mid-Atlantic Ridge (*B. puteoserpentis* and *B. azoricus*), the Gulf of Mexico (*B. brooksi*, *B. heckerae*, and *G. childressi*), and the Pacific (*N. manusensis*, *G. gladius*, and *V. insolatus*) (**Table 1**). Upon recovery, specimens were fixed in 2.5% glutaraldehyde (GA) and stored in PHEM buffer (PIPES, HEPES, EGTA, and MgCl₂;)(Montanaro et al., 2016) or Trump’s solution.

**Table 1:** Information on collected and processed specimen.

| **Species** | **Sampling Location** | **Latitude** | **Longitude** | **Depth (m)** | **Sampling Year** | **Fixation** | **Storage Buffer** | **Symbionts** |
|---|---|---|---|---|---|---|---|---|
| *B. puteoserpentis* | Semenov-2 | 13.51 N | -44.96 W | 2446.60 | 2016 | 2.5% GA | PHEM | Sulfur-oxidizing, methane-oxidizing |
| *B. azoricus* | Montsegur | 37.29 N | -32.28 W | 1700.00 | 2013 | 2.5% GA | Trump’s solution | Sulfur-oxidizing, methane-oxidizing |
| *B. brooksi* | MC 853 | 28.12 N | -89.14 W | 1073.00 | 2015 | 2.5% GA | PHEM | Sulfur-oxidizing, methane-oxidizing |
| *B. heckerae* | Chapopote | 21.89 N | -93.44 W | 2925.00 | 2015 | 2.5% GA | PHEM | Sulfur-oxidizing, methane-oxidizing |
| *G. childressi* | MC 853 | 28.12 N | -89.14 W | 1071.00 | 2015 | 2.5% GA | PHEM | Methane-oxidizing |
| *N. manusensis* | Haungaroa | -32.62 S | -179.62 W | 673.40 | 2017 | 2.5% GA | PHEM | Sulfur-oxidizing |
| *G. gladius* | Macauley cone | -30.21 S | -178.45 W | 291.14 | 2016 | 2.5% GA | PHEM | Sulfur-oxidizing |
| *V. insolatus* | Macauley cone | -30.21 S | -178.45 W | 290.20 | 2016 | 2.5% GA | PHEM | Sulfur-oxidizing |

### Sample preparation for transmission electron microscopy and focused ion beam milling combined with scanning electron microscopy

For transmission electron microscopy (TEM), individual gill filaments were sectioned and subjected to high-pressure freezing using a Leica EM ICE (Leica Microsystems) within 3 mm Cu/Au sample holders. Samples underwent a rapid freeze-substitution in acetone containing 1-2% osmium tetroxide (OsO₄), followed by triple washes in 100% acetone once at room temperature.

For focused ion beam milling and scanning electron microscopy (FIB-SEM), gill filaments fixed in glutaraldehyde were washed twice for five minutes in sodium cacodylate buffer at room temperature. *Bathymodiolus puteoserpentis* specimens, selected for their optimal preservation, were stained sequentially in buffer containing 1% OsO₄ and 0.8% potassium ferricyanide at 4°C for two hours. Further contrast enhancement was achieved by staining with 0.5% aqueous uranyl acetate for 30 minutes at 4°C, followed by three washes in MilliQ water. Filaments were high-pressure frozen in similar conditions as for TEM. Post freezing, samples were placed in 2 ml of acetone with 1% OsO₄ and 0.5% uranyl acetate, and gradually brought to room temperature over 90 minutes, then allowed to equilibrate at room temperature for 60 minutes prior to embedding.

For TEM and FIB-SEM infiltration and embedding was done following McDonald (McDonald, 2014). Gill filaments were centrifuged at 2,000xg for 30 seconds in 2 ml tubes sequentially containing 25%, 50%, 75%, and twice in 100% resin. For TEM, Agar Low Viscosity Resin was used, and for FIB-SEM, Epon Hard plus resin 812 was employed. Samples remained in 100% resin overnight at room temperature. The following day, they were transferred to fresh resin, embedded, and polymerized at 60°C for 24 to 48 hours within embedding molds.

For TEM, polymerized samples were sectioned into ultrathin sections (70 nm) using an Ultracut UC7 ultra-microtome (Leica Microsystems). Sections were mounted on formvar-coated slot grids and stained with 1-2% aqueous uranyl acetate for 20 minutes followed by 2% Reynold’s lead citrate for 8 minutes to enhance contrast.

For FIB-SEM, polymerized blocks were trimmed and polished using an Ultracut UC7 ultra-microtome with a 90° diamond knife to expose two optimal surfaces. Samples were then mounted onto SEM stubs using silver conductive epoxy, with the trimmed surfaces oriented upwards and towards the edge of the stub. Samples were gold sputter-coated using a Quorum Q150RS for 180 seconds at 30mA to prepare them for imaging.

### Ruthenium red staining for determining membrane porosity

Before the Ruthenium Red (RR) staining procedure, *B. puteoserpentis* gill filaments were washed three times for 10 minutes each in 0.1M CaCO buffer. The samples were then stained in 0.1M CaCO buffer containing 2% osmium tetroxide (OsO₄) and 0.5% RR. Staining was conducted under light-protected conditions at 4°C with agitation for 3 hours. Following the staining, there were three washing steps, each lasting 10 minutes, using 0.1M CaCO buffer. Once stained with RR and washed, the samples were dehydrated and embedded following the standard procedure for TEM samples. However, sections from this experiment were not counter-stained with uranyl acetate (UA) and lead citrate to preserve the visibility of the RR stain.

### Microscopy

For TEM analyses, ultra-thin sections were imaged either with a Quanta FEG 250 scanning electron microscope (FEI Company, USA) equipped with a STEM detector and operated at 20-30 kV using xT microscope control software (version 6.2.6.3123), or with a Jeol JEM-2100PLUS transmission electron microscope (Jeol, Japan) equipped with an Emsis XAROSA 20 megapixel CMOS camera (EMSIS GmbH, Germany) and operated at 80-120 kV using Radius software (EMSIS GmbH, Germany). FIB-SEM acquisition was conducted using a Crossbeam 550 (Carl Zeiss Microscopy GmbH). After locating the region of interest (ROI) within the sample, Atlas3D software (Fibics Inc. and Carl Zeiss Microscopy GmbH) was utilized for sample preparation and 3D acquisition. A 1 μm-thick platinum protective coating measuring 50 μm x 50 μm was first deposited using a 3nA FIB current. The rough trench was milled to expose the imaging cross-section with a 15nA FIB current, followed by a polishing step at 7nA. The 3D acquisition milling was performed using 1.5nA or 3nA FIB current. For SEM imaging, the beam was operated at 1.5kV/700pA in analytic mode using the EsB detector set at a collector voltage of 1.1kV, with a dwell time of 9-11 μs without line averaging. Datasets were acquired with isotropic voxel sizes of either 5 nm or 8 nm (**Table 2**).

**Table 2:** FIB-SEM datasets used in this study. All FIB-SEM datasets generated in this study will be made publicly available upon submission of the manuscript to a peer-reviewed journal.

| **Species** | **Sample** | **Resolution** | **Slices** | **Symbionts** | **Acquisition Area** | **3D Reconstruction** |
|---|---|---|---|---|---|---|
| *B. puteoserpentis* | M983 | 5 nm | 2074 | SOX only | Apical part of cell | Yes |
| *B. puteoserpentis* | M812 | 8 nm | 2683 | SOX and MOX | Small whole cell | Yes |

### Image processing and 3d visualization

Histogram adjustments for 2D-TEM images were carried out using Fiji (ver. 2.1.0/1.53c; Schindelin et al., 2012). Figure panels were composed using Adobe Illustrator 2021 (Adobe Systems Software, Ireland Ltd.). For FIB-SEM datasets, alignment was performed using the AMST alignment method (Hennies et al., 2020). Subsequently, a membrane prediction algorithm was applied to facilitate image segmentation.

Data normalization was conducted to utilize the full 8-bit depth range, and datasets were scaled to a 5 nm isotropic resolution. A modified convolutional neural network, based on Hennies et al. (2020), was implemented in PyTorch (Paszke et al., 2019) using a 3D U-Net architecture (Çiçek et al., 2016).

Following prediction, a top-hat filter was applied to the membrane predictions, followed by a distance transform as described in Beier et al. (2017). The outputs from the membrane prediction and distance transform were averaged which yielded the input for the semi-automated graphcut-based segmentation method implemented in MIB (ver. 2.702; Belevich et al., 2016). Due to the large size of the FIB-SEM datasets and membrane predictions, they were divided into multiple sub-stacks. Initial segmentation targeted the channel system and membrane invaginations, followed by symbiont labels and other organelles, with the cytosol being the last label segmented. Manual corrections were applied in MIB and Amira 2020.2 (Thermo Fisher Scientific). Segmented and corrected sub-stacks were then stitched into a comprehensive dataset using Fiji.

3D surface reconstructions were performed in Amira 2020.2 (Thermo Fisher Scientific). The process involved creating a surface, reducing faces, remeshing, and smoothing the surface. The number of faces was reduced to between 50,000 and 100,000 per label, with remeshing set to maintain 50% of the original mesh size. Surface meshes were visualized using the Direct Normals shading mode under Surface View.

### Sulfur-oxidizing symbionts analysis

The volume and length distribution of sulfur-oxidizing symbionts were analyzed using labels from the high-resolution dataset (5 nm voxel size, **Table 2**) in Amira. The separate objects function was used to isolate individual sulfur-oxidizing symbionts. Symbionts touching the image boundaries were removed using the selective border kill function. Volume and length data for each symbiont were extracted using the label analysis function under the basic measurement port. Size distribution analysis was conducted using the sieve analysis and analysis filter functions. Statistical parameters, including mean volume and length, standard deviation, maximum, and minimum values, were calculated using Excel.

### Feature analysis of TEM data

Morphometric measurements were performed on transmission electron microscopy (TEM) images using ImageJ (**Table 3**). Images were calibrated using the scale bar or microscope metadata associated with each micrograph, and all measurements were exported in micrometers. We measured four feature classes: apical pores, channels, sulfur-oxidizing symbionts, and methane-oxidizing symbionts. Pore diameter was measured across the narrowest visible opening connecting the apical surface to the channel system. Channel width was measured perpendicular to the long axis of the channel at clearly resolved membrane-bounded regions. Symbiont width was measured across the short axis of individual bacterial cells in sections where cell boundaries were clearly visible. Measurements were taken only from well-preserved regions in which membranes and feature boundaries could be unambiguously distinguished. Measurements were recorded together with host species, image/sample identifier, feature class, and length. For comparative analyses, feature classes were grouped as pores, channels, sulfur-oxidizing symbionts, and methane-oxidizing symbionts. Measurements were then used to compare the size distributions of pores and channels with the widths of bacterial symbionts across extracellularly symbiotic bathymodioline mussels. Statistical analyses were performed on the pooled feature measurements across species, and differences among feature classes were assessed using a Kruskal–Wallis test followed by pairwise Wilcoxon rank-sum tests with Benjamini–Hochberg correction for multiple comparisons.

**Table 3:** Feature measurements from TEM micrographs (µm). FIB-SEM-derived measurements reported in the Results are separate from these TEM measurements and are not included in this table.

| **Host** | **Feature** | **n** | **mean** | **sd** | **median** | **min** | **max** |
|---|---|---|---|---|---|---|---|
| *B. azoricus* | pore | 13 | 0.091 | 0.013 | 0.089 | 0.075 | 0.114 |
| *B. azoricus* | channel | 33 | 0.092 | 0.019 | 0.092 | 0.064 | 0.155 |
| *B. azoricus* | SOX | 60 | 0.359 | 0.060 | 0.353 | 0.240 | 0.548 |
| *B. azoricus* | MOX | 10 | 1.036 | 0.129 | 1.074 | 0.821 | 1.178 |
| *B. brooksi* | pore | 8 | 0.100 | 0.020 | 0.101 | 0.069 | 0.127 |
| *B. brooksi* | channel | 13 | 0.154 | 0.055 | 0.140 | 0.085 | 0.279 |
| *B. brooksi* | SOX | 19 | 0.393 | 0.062 | 0.383 | 0.264 | 0.521 |
| *B. brooksi* | MOX | 20 | 1.025 | 0.160 | 1.065 | 0.634 | 1.226 |
| *B. heckerae* | pore | 3 | 0.074 | 0.021 | 0.063 | 0.062 | 0.098 |
| *B. heckerae* | channel | 17 | 0.092 | 0.019 | 0.092 | 0.068 | 0.133 |
| *B. heckerae* | SOX | 8 | 0.263 | 0.026 | 0.259 | 0.234 | 0.308 |
| *B. heckerae* | MOX | 5 | 1.283 | 0.116 | 1.261 | 1.167 | 1.476 |
| *B. puteoserpentis* | pore | 8 | 0.105 | 0.010 | 0.106 | 0.090 | 0.119 |
| *B. puteoserpentis* | channel | 14 | 0.098 | 0.010 | 0.098 | 0.085 | 0.115 |
| *B. puteoserpentis* | SOX | 33 | 0.292 | 0.033 | 0.300 | 0.210 | 0.358 |
| *B. puteoserpentis* | MOX | 23 | 1.004 | 0.081 | 1.015 | 0.825 | 1.175 |
| *G. gladius* | pore | 6 | 0.074 | 0.009 | 0.075 | 0.064 | 0.083 |
| *G. gladius* | channel | 5 | 0.062 | 0.018 | 0.059 | 0.043 | 0.085 |
| *G. gladius* | SOX | 34 | 0.431 | 0.073 | 0.427 | 0.287 | 0.652 |
| *V. insolatus* | pore | 9 | 0.060 | 0.023 | 0.052 | 0.033 | 0.097 |
| *V. insolatus* | channel | 60 | 0.122 | 0.037 | 0.117 | 0.047 | 0.199 |
| *V. insolatus* | SOX | 54 | 0.369 | 0.060 | 0.367 | 0.221 | 0.532 |

### Phylogenomic Reconstruction

Full-length mitochondrial COI, NADH4, and 16S rRNA, together with nuclear 18S rRNA, 28S rRNA, and histone H3 (H3) gene sequences representing bathymodioline mussels and outgroup taxa were retrieved from NCBI. Accession numbers for all publicly available sequences included in the analyses are provided in **Table 4**. To complement these datasets, Bathymodiolus spp. from the 5ʹ and 9ʹ hydrothermal vent fields of the South Mid-Atlantic Ridge (SMAR) and “Nipponiomodiolus” sp. from Tonga were collected during research cruises M78-2 and SO263 using a remotely operated vehicle (ROV). Following recovery, mussels were dissected on board, and gill tissue was preserved for molecular analyses by snap-freezing in liquid nitrogen and storage at −80 °C. DNA was extracted from gill tissue using the DNeasy Blood & Tissue Kit (Qiagen, Germany), and sequencing libraries were prepared from total genomic DNA and subjected to paired-end 150 bp Illumina sequencing at the Max Planck Genome Centre (Cologne, Germany). The resulting paired-end Illumina reads were used for de novo assembly of nuclear and mitochondrial genomic sequences and subsequent phylogenetic analyses. Raw paired-end Illumina reads were quality-filtered and adapter-trimmed using the quality-control workflow implemented in anvi’o with Illumina-utils (Eren et al., 2013, 2020). Filtered reads were assembled de novo using MEGAHIT (--presets meta-large --min-contig-len 1500) (Li et al., 2015). Nuclear ribosomal RNA genes (18S and 28S) were identified from the assembled contigs using Barrnap in eukaryotic mode (https://github.com/tseemann/barrnap). Complete or near-complete mitochondrial genomes were assembled directly from the quality-filtered paired-end reads using MitoZ v3.6 using the Mollusca reference database and default parameters (Meng et al., 2019). The recovered mitochondrial genes (COI, NADH4, and 16S rRNA) and nuclear ribosomal genes (18S and 28S) were extracted and added to the corresponding reference datasets. Each gene dataset was aligned independently using MAFFT (--auto --adjustdirection -reorder) (Katoh et al., 2019). The multiple sequence alignment was trimmed using trimAl (-gt 0.8 -cons 40) (Capella-Gutierrez et al., 2009). The trimmed multiple sequence alignments were concatenated into a partitioned supermatrix, with each gene retained as a separate partition. A maximum-likelihood phylogenetic tree was built with IQ-TREE2 using the concatenated alignment and partition file (-m MFP -B 1000 --alrt 1000 --abayes) (Minh et al., 2020).

**Table 4:** Accession numbers of selected genes used for phylogenetic analyses of bathymodioline mussels. Newly generated sequencing data will be deposited in a public repository and made available upon submission of the manuscript to a peer-reviewed journal. Corresponding accession numbers will be added once available.

| Genus | Species | *cox1* | *16S rRNA* | *nad4* | *18S rRNA* | *28S rRNA* | *histone H3* |
|---|---|---|---|---|---|---|---|
| *Lignomodiolus* | ESU G | FJ937161 | HF545062 | HF545206 | KF611710 | GU065778 | HF545139 |
| *Lignomodiolus* | ESU R | HF545114 | HF545063 | HF545191 | KF611708 | HF545025 | HF545145 |
| *Lignomodiolus* | ESU S | HF545117 | HF545061 | HF545194 | KF611707 | HF545026 | HF545146 |
| *Lignomodiolus* | SAL4 | HF545124 | HF545064 | DQ863948 | DQ340796 | HF545027 | HF545172 |
| *Nipponiomodiolus* | *aduloides* | HF545118 | HF545060 | HF545200 | / | HF545036 | HF545128 |
| *Nipponiomodiolus* | *manusensis* | KU597592 | HF545059 | HF545184 | KF611718 | HF545035 | MN986901 |
| *Bathymodiolus* | *heckerae* | JN021264 | / | AY130246 | AF221639 | AY781138 | / |
| *Bathymodiolus* | antarcticus | AF456317 | / | AY649809 | AY649823 | AY781140 | / |
| *Bathymodiolus* | *brooksi* | JN021265 | HF545056 | HF545178 | AY649826 | HF545032 | HF545133 |
| *Bathymodiolus* | *puteoserpentis* | KU597630 | HF545053 | HF545176 | AF221640 | HF545033 | HF545163 |
| *Bathymodiolus* | *azoricus* | KU597600 | KF611758 | AB175319 | AY649822 | AY781148 | KF720621 |
| *Bathymodiolus* | *thermophilus* | KU597628 | KF611760 | MN986919 | AF221638 | GU966640 | KF720623 |
| *Bathymodiolus* | *septemdierum* | AB101430 | AP014562 | AB175318 | / | / | KP881000 |
| *Bathymodiolus* | *marisindicus* | AB170045 | MT916745 | AB175312 | AY649818 | AY781147 | MN727863 |
| *Benthomodiolus* | *geikotsucola* | HF545103 | HF545049 | HF545180 | AB679345 | HF545023 | HF545149 |
| *Benthomodiolus* | sp. Juan de Fuca | KF611694 | KF611734 | HF545177 | KF611702 | KF611699 | HF545173 |
| *Benthomodiolus* | *lignocola* | AY275545 | KF611733 | AY649817 | AF221648 | AY781131 | KF720596 |
| *Gigantidas* | *childressi* | KU597646 | DQ177885 | EU288184 | AF221641 | MG520047 | / |
| *Gigantidas* | *horikoshii* | HF545113 | HF545086 | HF545190 | / | HF545043 | HF545150 |
| *Gigantidas* | *japonicus* | HF545108 | HF545081 | HF545185 | / | HF545039 | HF545154 |
| *Gigantidas* | *platifrons* | AB250695 | KR003280 | AB762066 | / | HF545029 | HF545162 |
| *Gigantidas* | *securiformis* | AB170053 | HF545079 | HF545186 | / | HF545037 | HF545166 |
| *Gigantidas* | *gladius* | AY649802 | HF545085 | AY649813 | AY649821 | AY781149 | HF545174 |
| *Gigantidas* | *taiwanensis* | GU966638 | KF611746 | HF545215 | KF611711 | GU966641 | KF720608 |
| *Gigantidas* | *mauritanicus* | KU597623 | KF611747 | EU288179 | KF611712 | FJ890504 | KF720609 |
| *Gigantidas* | *tangaroa* | AY608439 | KF611748 | HF545203 | AY649820 | HF545038 | KF720610 |
| *Gigantidas* | *crypta* | EU702321 | KF611751 | HF545182 | AB539008 | HF545041 | KF720613 |
| *Gigantidas* | *haimaensis* | MK534977 | MK534971 | MK534976 | MK534966 | / | MK534961 |
| *Idas* | *macdonaldi* | AY649804 | HF545092 | AY649816 | AF221647 | AY781145 | / |
| *Idas* | *washingtonia* | AY275546 | HF545073 | AY649815 | AF221645 | EU683260 | / |
| *Idas* | ESU D | HF545116 | HF545091 | HF545193 | / | HF545028 | HF545136 |
| *Idas* | Med | / | HF545093 | HF545216 | / | FJ159555 | HF545152 |
| *Idas* | ESU C | / | HF545090 | HF545208 | / | / | HF545153 |
| *Idas* | SAL1 | FJ937272 | KF611761 | DQ863951 | DQ340795 | HF545024 | KF720624 |
| *Idas* | ESU P | FJ937228 | KF611762 | HF545211 | KF611721 | GU065852 | KF720625 |
| *Idas* | ESU O | FJ937212 | KF611763 | HF545199 | KF611722 | GU065764 | KF720626 |
| *Idas* | ESU K | FJ937192 | KF611764 | / | KF611723 | GU065869 | KF720627 |
| *Idas* | sp. D | EU702359 | KF611765 | / | KF611724 | EU683281 | KF720628 |
| *Idas* | sp. C | EU702377 | KF611766 | / | KF611725 | EU683271 | KF720629 |
| *Idas* | ESU M | FJ937202 | KF611767 | HF545212 | KF611726 | GU065845 | KF720630 |
| *Idas* | ESU L | FJ937201 | KF611768 | HF545196 | KF611727 | GU065770 | KF720631 |
| *Idas* | ESU N | FJ937205 | KF611769 | / | KF611728 | GU065844 | KF720632 |
| *Idas* | *iwaotakii* | AB257523 | HF545099 | HF545218 | KF611729 | HF545021 | KF720634 |
| *Idas* | *modiolaeformis* | KT216500 | KF611772 | / | KF611730 | / | KF720635 |
| *Modiolus* | *rumphii* | KC429094 | KC429248 | / | KC429330 | KC429423 | KC429165 |
| *Modiolus* | *modiolus* | KX452400 | KX901458 | EF526453 | AF124210 | EF526455 | KY568767 |
| *Nypamodiolus* | *japonica* | FJ937078 | HF545072 | AB478475 | KF611717 | GU065856 | HF545151 |
| *Nypamodiolus* | *longissima* | EU350072 | HF545074 | HF545175 | DQ340799 | GU065761 | HF545157 |
| *Nypamodiolus* | *simpsoni* | KF611695 | KF611773 | / | KF611731 | KF611700 | KF720594 |
| *Tamu* | *fisheri* | AY649803 | HF545065 | HF545181 | AF221642 | HF545030 | HF545148 |
| *Terua* | ESU T | FJ937283 | HF545089 | HF545197 | KF611720 | GU065804 | HF545147 |
| *Terua* | *pacifica* | AB257528 | HF545066 | HF545192 | AB539009 | HF545040 | HF545161 |
| *Terua* | *arcuatilis* | FJ937036 | KF611756 | HF545207 | KF611719 | GU065880 | KF720619 |
| *Terua* | *argenteus* | LM992892 | LM992902 | LM992900 | LM992893 | LM992895 | LM992897 |
| *Vulcanidas* | ESU E | FJ937079 | HF545069 | HF545198 | KF611704 | GU065791 | HF545137 |
| *Vulcanidas* | ESU F | FJ937127 | HF545070 | HF545205 | KF611705 | GU065809 | HF545138 |
| *Vulcanidas* | SAL3 | FJ937273 | HF545068 | DQ863949 | DQ340800 | GU065752 | HF545165 |
| *Vulcanidas* | *insolatus* | FJ767936 | KF611739 | HF545189 | KF611706 | / | KF720601 |
| *Bathymodiolus* | sp 5 South | *Pending* | *Pending* | *Pending* | *Pending* | *Pending* | *Pending* |
| *Bathymodiolus* | sp 9 South | *Pending* | *Pending* | *Pending* | *Pending* | *Pending* | *Pending* |
| *Nipponiomodiolus* | sp Tonga | *Pending* | *Pending* | *Pending* | *Pending* | *Pending* | *Pending* |
| *Bathymodiolus* | *billschneideri* | MN986815 | MN977823 | / | MN978735 | MN978745 | MN986898 |
| *Bathymodiolus* | *earlougheri* | MN986865 | MN977824 | MN986913 | MN978739 | MN978747 | MN986900 |
| *Bathymodiolus* | *nancyschneiderae* | MN895215 | MN977827 | MN986917 | MN978742 | MN978750 | MN986903 |

## Data availability

The sequencing and electron microscopy data (TEM and FIB-SEM) generated in this study will be deposited in appropriate public repositories and made publicly available upon submission of the manuscript to a peer-reviewed journal. Accession numbers and repository links will be provided once available. Previously published sequences used for phylogenetic analyses are listed in Table 4.

## Authors’ contributions

R.S.J.: Investigation, Formal analysis, Visualization, Writing - original draft, Review & editing.

M.F.: Conceptualization, Investigation, Formal analysis, Visualization, Writing - original draft, Review & editing.

J.H.: Software, Formal analysis, Review & editing. N.L.S.: Investigation, Review & editing.

J.C.-A.: Formal analysis, Review & editing.

Y.S.: Conceptualization, Supervision, Review & editing.

N.D.: Conceptualization, Supervision, Funding acquisition, Review & editing.

N.L.: Conceptualization, Investigation, Methodology, Supervision, Review & editing.

## Acknowledgements

We thank the captains, crew members, and ROV pilots of cruises M126, M82-3, and NA58, M190. We also thank Wiebke Ruschmeier and Miriam Sadowski for their assistance with sample preparation and 3D segmentation as well as Kaitlyn Ho and Paulina Cherek for support in TEM preparation and image acquisition. We thank the Electron Microscopy Core Facility (EMCF) at the European Molecular Biology Laboratory (EMBL) for their support.

