## Supplement for "Open relationships: Thousands of pores per gill cell connect symbiont chambers to seawater in deep-sea mussels"


### Supplementary Note 1 - Bacteriocytes containing only sulfur-oxidizing symbionts and symbiont cell morphometrics

In addition to bacteriocytes containing both symbiont types, we identified less abundant bacteriocytes that exclusively contained sulfur-oxidizing symbionts (**Figure 1 c, e, Figure S 3**). These cells showed the same major host-cell features as mixed bacteriocytes, including hypertrophy, loss of apical microvilli, and a compartment-channel architecture continuous with the apical surface. Within sulfur-oxidizer-only bacteriocytes, symbionts occupied the same extracellular compartment but showed no obvious spatial sub-organization within the lumen (**Figure S 3**).

To examine size variation and putative division states within this extracellular host-derived niche, we performed morphometric analyses using the high-resolution FIB-SEM dataset. Sulfur-oxidizing symbionts had an average length of $1.38 \pm 0.41$ µm and an average volume of $1.26 \pm 0.38$ $µm^3$ (**Figure S 3**). Most symbionts (314 out of 414) fell within one standard deviation of the mean volume (**Figure S 3**), while a smaller fraction of cells were either markedly smaller or larger. Enlarged symbionts with elongated morphologies were consistent with a putative division state and accounted for approximately 15% of the analyzed sulfur-oxidizing population. However, because these data are based on static ultrastructure, they do not resolve growth dynamics directly.

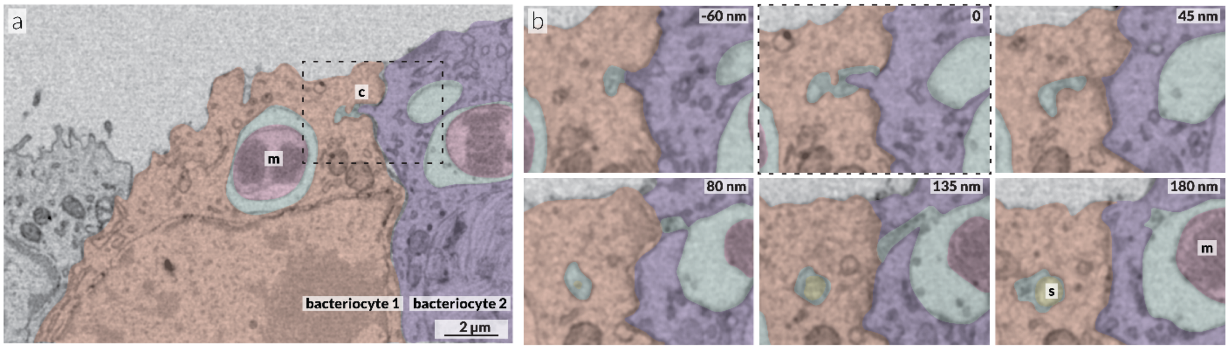


**Figure S 1: The channel system of *B. puteoserpentis* gill cells is connected not only to the apical cell surface but also to the side of the host cell.** FIB-SEM images showing two adjacent bacteriocytes (orange and purple). The black box highlights the region where a channel connects to the side of the host cell (a). The small zoom-ins (b) demonstrate how the channel connects to the side of the host cell and how a new channel begins in the neighboring host cell. These connections are shown over a series of different Z-planes of the image stack, with the Z-plane number indicated in the top right corner of each zoom-in. The colors represent the channels (blue), the methane-oxidising symbionts (magenta), the sulfur-oxidizing symbiont (yellow), and the two bacteriocytes. Abbreviations: c channel, m methane oxidizer, s sulfur oxidizer.

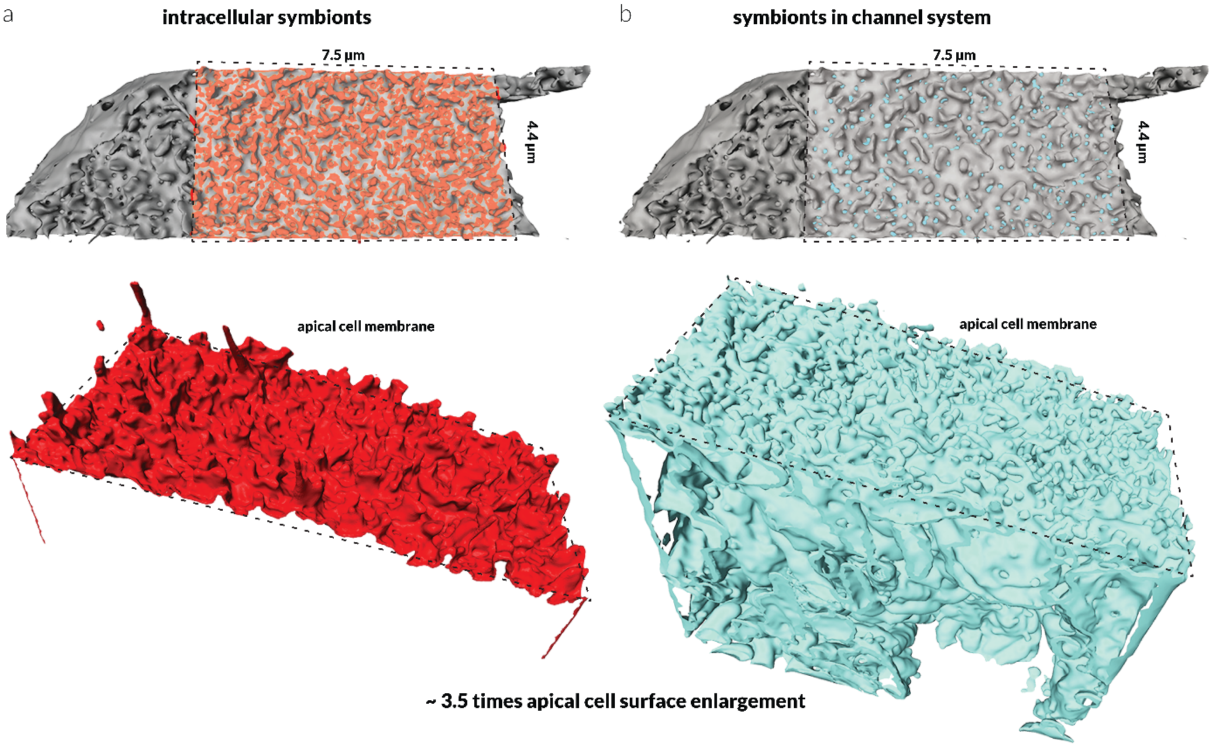


**Figure S 2: Apical surface enlargement in *B. puteoserpentis* gill epithelial cells.** A 3D model of the apical cell membrane in a bacteriocyte containing modelled intracellular symbionts was generated from the high resolution FIB-SEM dataset evaluating the membrane enlargement of a cell with and without channels and pores. For the first model, a *B. puteoserpentis* bacteriocyte channel system was virtually closed, and the resulting cell surface is displayed in red (a) The second model (b) shows the actual apical cell membrane, which is approximately 3.5 times larger than the cell surface shown in a.

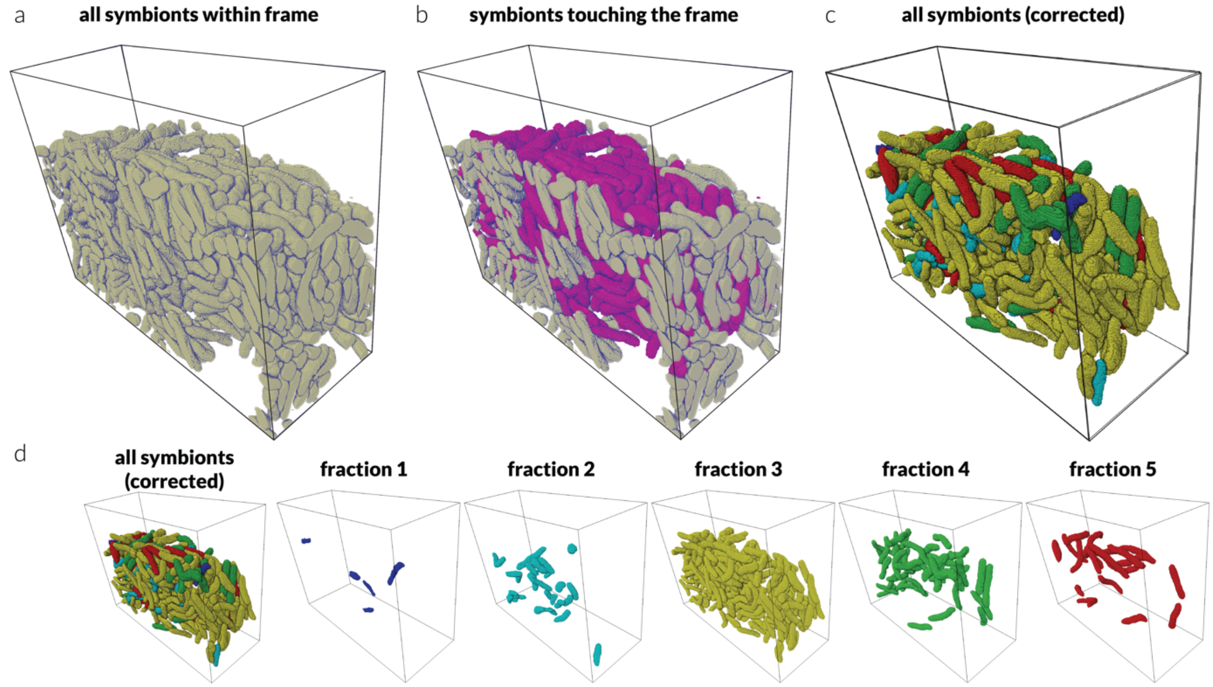


| | all symbionts (corrected) | fraction 1 | fraction 2 | fraction 3 | fraction 4 | fraction 5 |
|---|---|---|---|---|---|---|
| **mean volume:** | 0.32 µm3 (± 0.09) | 0.09 µm3 (± 0.02) | 0.19 µm3 (± 0.02) | 0.29 µm3 (± 0.05) | 0.45 µm3 (± 0.02) | 0.57 µm3 (± 0.09) |
| **min volume:** | 0.06 µm3 | 0.06 µm3 | 0.14 µm3 | 0.22 µm3 | 0.41 µm3 | 0.51 µm3 |
| **max volume:** | 0.89 µm3 | 0.12 µm3 | 0.22 µm3 | 0.41 µm3 | 0.49 µm3 | 0.89 µm3 |
| **mean length:** | 1.37 µm (± 0.41) | 0.43 µm (± 0.09) | 0.86 µm (± 0.10) | 1.30 µm (± 0.21) | 1.95 µm (± 0.09) | 2.51 µm (± 0.40) |
| **min length:** | 0.27 µm | 0.27 µm | 0.63 µm | 0.96 µm | 1.79 µm | 2.20 µm |
| **max length:** | 3.89 µm | 0.53 µm | 0.96 µm | 1.76 µm | 2.15 µm | 3.89 µm |
| **no. of SOX:** | 414 | 6 | 32 | 314 | 44 | 18 µm |

**Figure S 3: Different size fractions of *B. puteoserpentis* sulfur-oxidizing symbionts are evenly distributed throughout the gill epithelial cell.** 3D reconstruction of all the sulfur-oxidizing symbionts (grey) in the high resolution dataset (a). To analyze only complete sulfur-oxidizing symbionts, we identified cells (shown in magenta) that did not touch the image boundaries and excluded all others (grey) from the analysis (b). The sulfur-oxidizing symbionts identified in panel b (magenta) were grouped into five size fractions based on their volume (c). Each size fraction is displayed within its own bounding box, showing the spatial distribution of the individual symbionts within the 3D dataset (d). The respective size fractions are presented below each overview image. Statistical analysis of all size fractions shows that most sulfur-oxidizing symbionts fall into fraction 3, which corresponds to the overall mean size of all symbionts analyzed. The black bounding box indicates the dimensions of the original image stack.

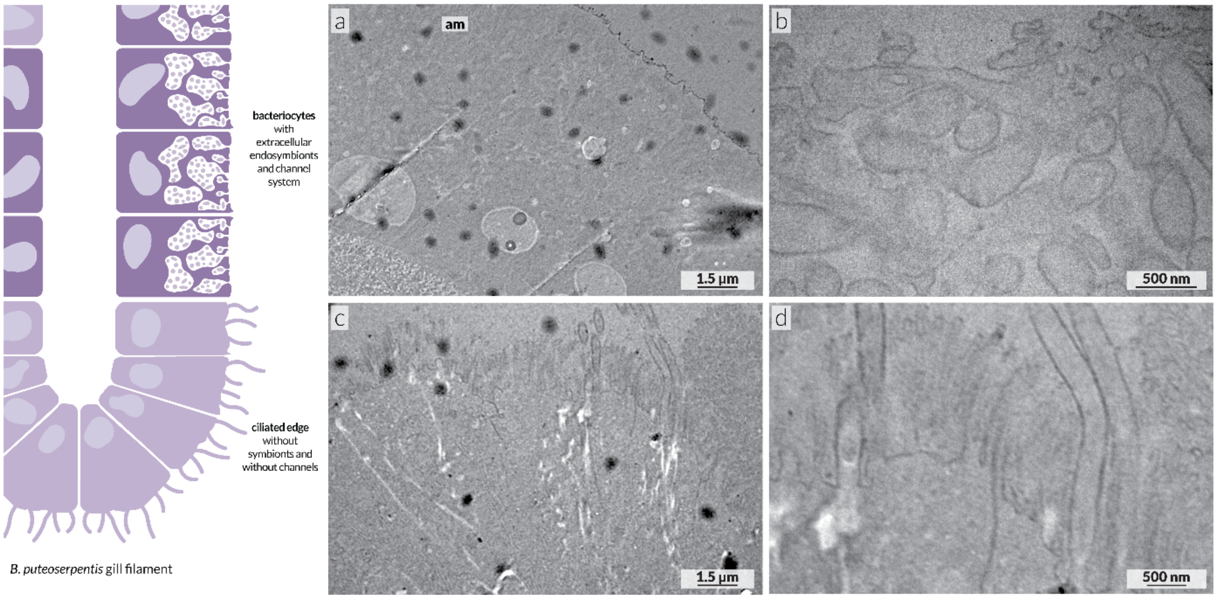


**Figure S 4: Ruthenium red control of unstained and uncontrasted *B. puteoserpentis* gill cells.** TEM of an uncontrasted and unstained *B. puteoserpentis* bacteriocyte show no signal coming from the cell surface or bacteria (a, b). The same can be observed in the ciliated edge cells (c, d). This indicates that the ruthenium red stain (presented in **Figure 2**) is specific and shows that the channel system is open to the outside.

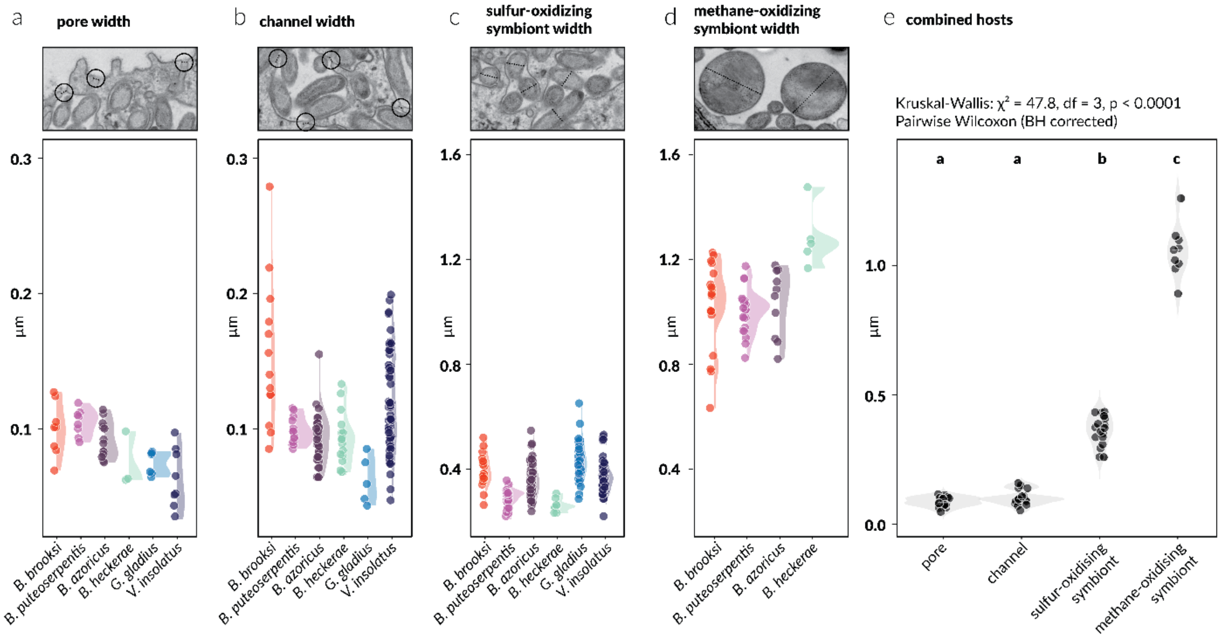


**Figure S 5: Measurements of pore, channel, sulfur-oxidizing symbiont, and methane-oxidizing symbiont widths across extracellularly symbiotic bathymodioline mussels.** Measurements were obtained from TEM micrographs of *B. brooksi*, *B. puteoserpentis*, *B. azoricus*, *B. heckerae*, *G. gladius*, and *V. insolatus* (a-d) showing no significant differences within a measured feature. Individual measurements are shown and measurements are technical subsamples. Combined measurements across all species show that pores and channels are consistently smaller than sulfur-oxidizing and methane-oxidizing symbionts (e). Violin plots show the distribution of individual measurements. Different letters indicate significant differences between groups based on pairwise Wilcoxon tests with Benjamini-Hochberg correction following a significant Kruskal-Wallis test ($\chi^2 = 47.8$, df = 3, $p < 0.0001$).

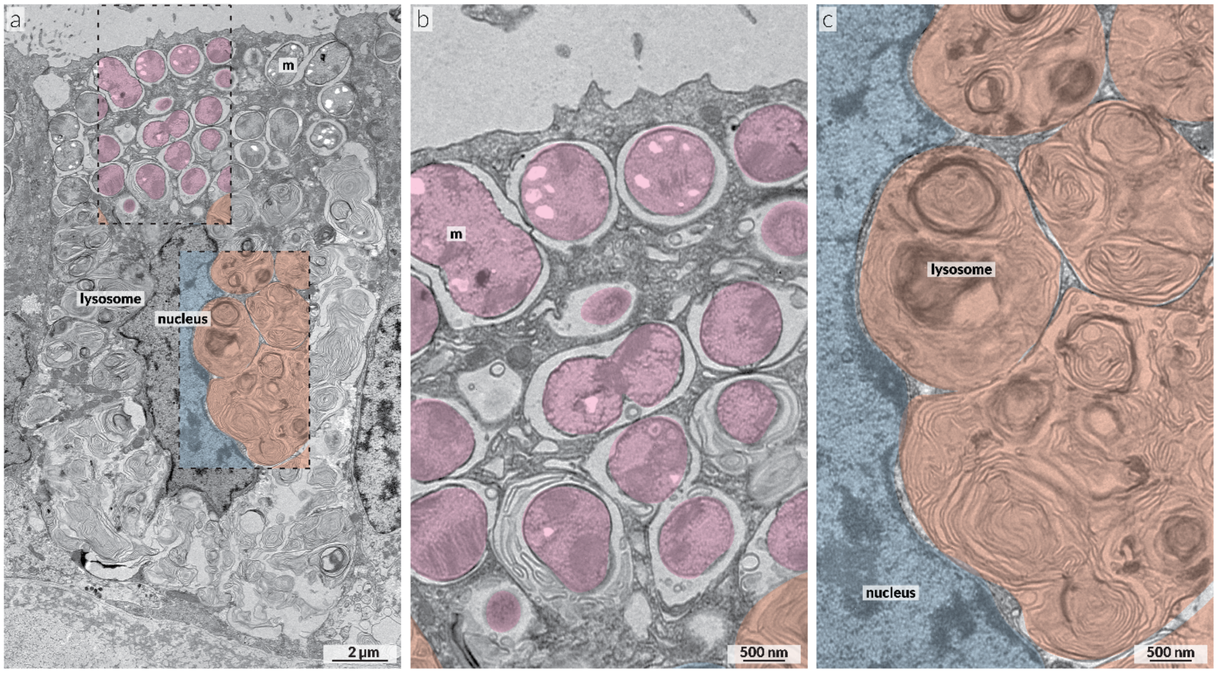


**Figure S 6: The methane-oxidizing symbionts of *G. childressi* reside intracellularly.** TEM images showing a bacteriocytes of *G. childressi* (a) with methane oxidizing symbionts (magenta) residing intracellularly within vacuoles inside the host cytoplasm (b) and their lysosomal digestion (orange) towards the basal part of the cell (c). Abbreviations: m methane oxidizer.

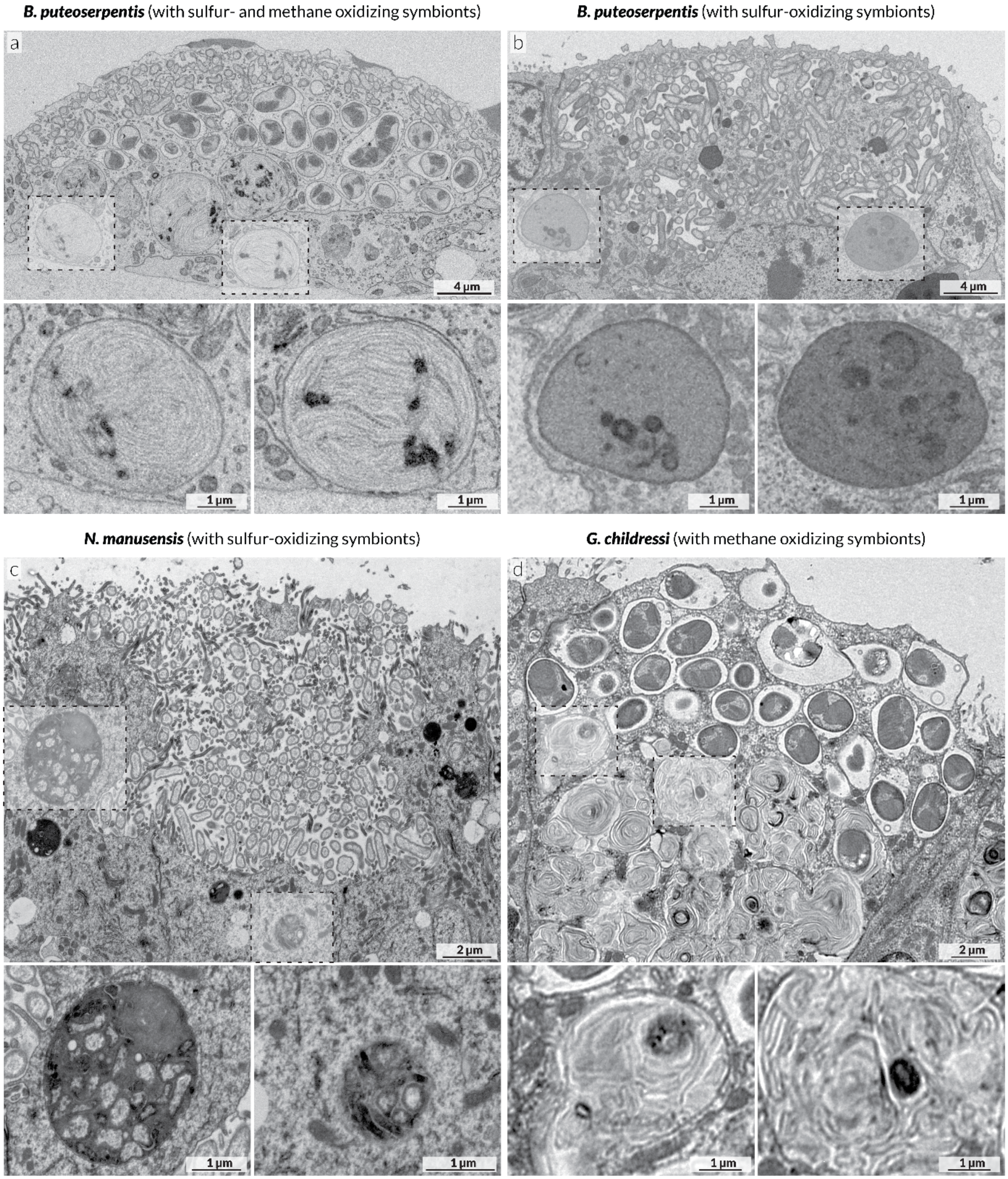


**Figure S 7: Lysosomal digestion of sulfur-oxidizing and methane-oxidizing symbionts across different hosts.** TEM comparison of lysosomes in the bacteriocytes of *B. puteoserpentis*, *N. manusensis*, and *G. childressi*. Lysosomes of *B. puteoserpentis* bacteriocytes harboring both sulfur-oxidizing and methane-oxidizing symbionts have a roundish morphology and contain membranous structures (a) while lysosomes harboring only sulfur-oxidizing symbionts are roundish and electron-dense (b). Lysosomes of *N. manusensis* bacteriocytes with only sulfur-oxidizing symbionts show a similar morphology to those of *B. puteoserpentis* harboring only sulfur-oxidizing symbionts, being roundish and electron-dense (c). Lysosomes of *G. childressi* bacteriocytes with only methane-oxidizing symbionts exhibit a morphology similar to those of *B. puteoserpentis* harboring both sulfur-oxidizing and methane-oxidizing symbionts, with roundish lysosomes filled with membranous structures (d).
